# Cytomegalovirus US11 exploits Derlin-1 oligomerization and unconventional ubiquitin ligase recruitment to mediate MHC class I degradation

**DOI:** 10.64898/2026.12.18.775347

**Authors:** Anna-Katharina Pfitzner, Tom Rapoport

**Affiliations:** Department of Cell Biology, Harvard Medical School, Boston, MA USA and Howard Hughes Medical Institute

## Abstract

Human cytomegalovirus exploits its US11 protein to trigger proteasomal degradation of MHC class I heavy chains (HC), thereby evading cytotoxic T cell immunosurveillance. US11 acts together with Derlin1, a rhomboid family protein, and the RING finger ubiquitin ligase TMEM129, but the molecular mechanism of HC degradation remains unclear. Using cryo-EM, we show that Derlin1 assembles into a trimer whose lateral gates face a central thinned membrane region. Unlike ubiquitin ligases that associate with the lateral gate of monomeric rhomboid-like proteins, TMEM129 binds the exterior of the Derlin1 trimer and positions its RING finger above the lateral gate, converting Derlin1 into a quasi-ubiquitin ligase. US11 engages Derlin1’s lateral gate and promotes the formation of Derlin1 oligomers that enable HC translocation through the membrane. Together, our findings lead to a mechanistic model for Derlin1-dependent protein degradation and define oligomerizing Derlin family proteins as a distinct, ubiquitous branch of protein quality control.

## Introduction

Human cytomegalovirus (HCMV) is a ubiquitous beta-herpesvirus that establishes lifelong latent infection. Though typically asymptomatic in immunocompetent individuals, HCMV causes significant morbidity and mortality in immunocompromised patients, including transplant recipients and individuals with HIV/AIDS, and remains the leading viral cause of congenital birth defects ^1^. Central to HCMV’s ability to establish persistent infection is its extensive arsenal of immunoevasins, i.e. viral proteins that dismantle host antigen presentation and immune surveillance pathways, allowing infected cells to evade detection and elimination by the immune system ^2^. A principal target of this evasion strategy is the MHC class I (MHC-I) antigen presentation pathway, which normally displays peptide fragments derived from intracellular proteins, including viral antigens, on the cell surface. Downregulation of MHC-I prevents recognition of infected cells by cytotoxic CD8+ T cells and allows the virus to propagate (for review, see ^3–5^).

One major route by which HCMV downregulates MHC-I is through the viral glycoprotein US11, which hijacks the endoplasmic reticulum (ER)-associated degradation (ERAD) pathway to degrade the heavy chain of MHC-I ^6^. ERAD is a quality-control system normally dedicated to eliminating misfolded or unassembled proteins from the ER (for review, see ^7–9^). ERAD relies on membrane-embedded ubiquitin ligases that recognize and polyubiquitinate substrates in preparation for their translocation into the cytosol and subsequent degradation by the proteasome. The best-characterized of such ligases is Hrd1 in S. cerevisiae, a multi-pass membrane protein with a cytosolic RING finger ^10,11^. Hrd1 associates with the multi-pass protein Der1, a catalytically inactive member of the rhomboid protease family ^12–15^. Hrd1 has a lateral gate towards the lipid between transmembrane helices (TMHs) 3 and 8, and Der1 has a lateral gate between TMH2 and TMH5, which in proteolytically active homologs opens to allow the entry of transmembrane substrates ^16–18^. In the Hrd1-Der1 complex, the two lateral gates face one another in a thinned membrane region that is thought to lower the energy barrier for moving the polypeptide substrate through the ER membrane into the cytosol ^19^. Metazoans have homologs of Hrd1 (SYVN1 and gp78) ^20–23^ and Der1 (Derlin1-3) ^24–27^, Although the core mechanism of ERAD is conserved, the functional contributions and mechanistic roles of individual components, particularly the Derlin proteins and additional E3 ubiquitin ligases, remain to be fully characterized. In fact, Derlins are more closely related in sequence to Dfm1 of S. cerevisiae, a rhomboid-like protein whose function is still being characterized ^28–32^. Degradation begins when the viral single-pass ER membrane protein US11 engages newly synthesized HC through a luminal interaction ^6,33^. US11 then binds Derlin1 ^34,35^, which in turn is associated with TMEM129, a RING-finger ubiquitin ligase with three predicted TMHs ^36–38^. The Derlin1–TMEM129 complex polyubiquitinates HC on its cytosolic tail, marking it for extraction by the AAA-ATPase p97 ^39–41^. This ATPase binds to a SHP-motif in a C-terminal segment of Derlin1 ^24,42,43^, pulls the polyubiquitinated HC into the cytosol, and transfers it to the 26S proteasome for degradation ^6^. The US11-triggered process proceeds much faster than conventional cellular ERAD, with a half-life of less than 5 minutes ^6^.

Although the components of the US11 pathway were identified years ago ^44^, the molecular mechanism by which they act remains poorly understood. How exactly is HC delivered to the ligase complex and polyubiquitinated? How is the large luminal domain of HC and the attached N-glycan moved across the ER membrane into the cytosol for proteasomal degradation? Does the TMEM129 ligase, like Hrd1, form the translocation conduit? What is the role of Derlin1?

Here, we report a cryo-electron microscopy (cryo-EM) structure of the TMEM129–Derlin1 complex. Our findings reveal how US11 repurposes the cellular ERAD machinery to selectively degrade HC, yielding a mechanistic model of the US11 pathway that enables HCMV to evade host immune surveillance. Our results also indicate that Derlin1 belongs to a ubiquitous class of oligomeric Derlin family proteins involved in protein quality control.

## Results

### Structure of the TMEM129-Derlin1 complex

To determine the mechanism of US11-triggered HC degradation, we first determined a cryo-EM structure of the human TMEM129–Derlin1 complex (Fig. 1A-C). SBP-tagged full-length Derlin-1 was co-expressed with FLAG-tagged TMEM129 lacking its RING-finger domain (ΔRING-TMEM129) in mammalian FreeStyle 293 cells. The complex was purified on streptavidin and FLAG-antibody columns, followed by size-exclusion chromatography (SEC) (Fig. S1A). The sample was subjected to cryo-EM single-particle analysis, resulting in a density map of 3.52 Å overall resolution (Fig. S1B-E). The map allowed model building for both proteins, with the exception of the C-terminal tail of Derlin1 (residues 215–251), including the p97 binding site (residues 241-248) (Fig. 1C; Fig. S2A-C; Table S1).

**Figure 1.**
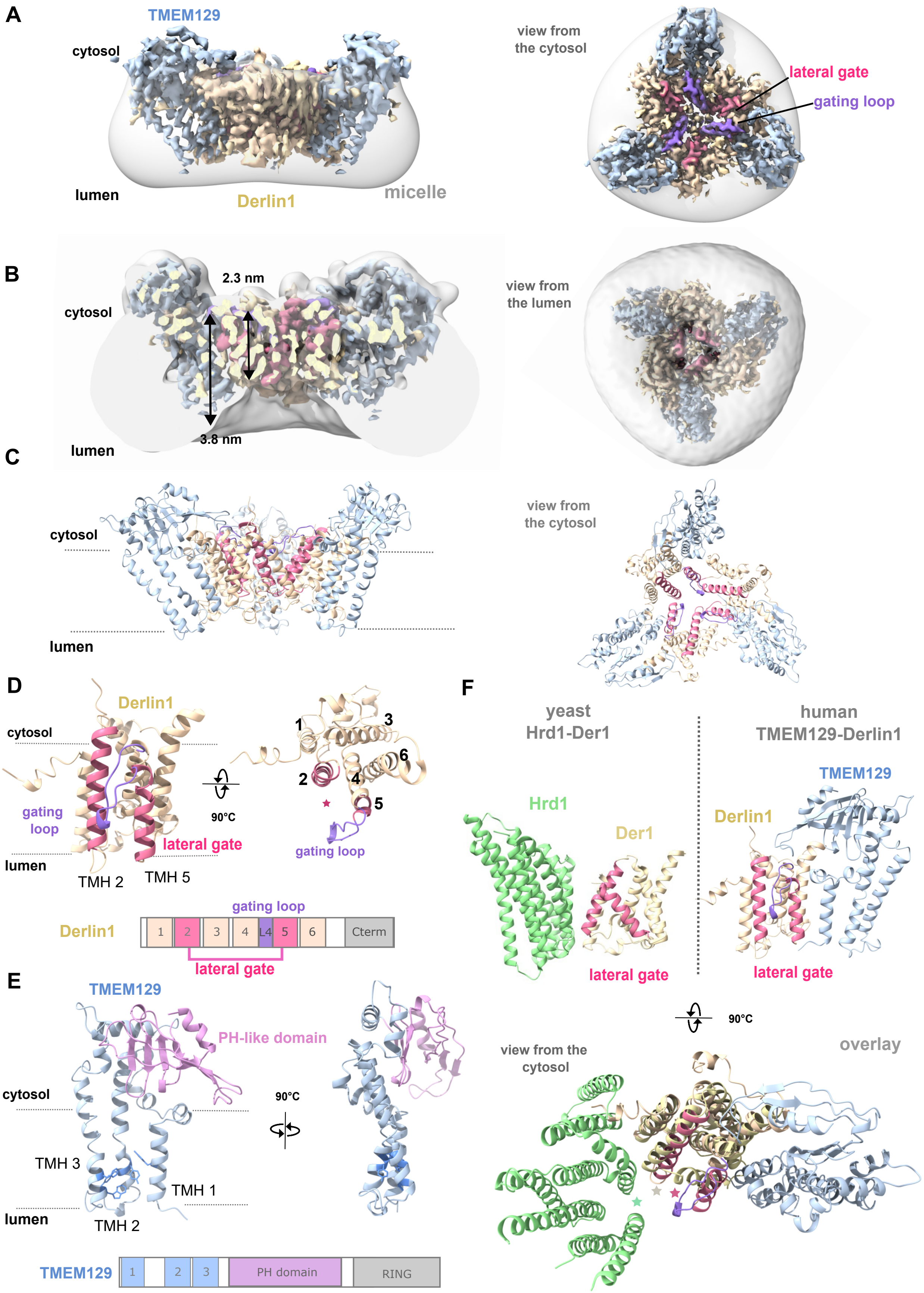
Cryo-EM structure of the human Derlin1-TMEM129 complex. (A) Density map of the complex in two views. Derlin1 is in yellow and TMEM129 in blue. The detergent micelle is in grey. In the right panel, the lateral gates and gating loops of Derlin1 are in red and purple, respectively. (B) As in (A), but showing a cut-away view in the left panel and a view from the lumen in the right panel. Note the indentation of the micelle at the center of the trimeric complex. (C) Cartoon model of the complex in two views, with the lateral gates highlighted in red. (D) Model of one Derlin1 protomer in two views. The TMHs bordering the lateral gate (red star) are in red and the gating loop in purple. The TMHs are numbered in the right panel. The lower panel shows the domain organization of Derlin1. (E) Model of TMEM129 in two views, with the domain organization shown below. The PH-like domain is in pink. (F) The upper panels show cartoon models of the yeast Der1-Hrd1 complex (yellow/green; PDB code 6vjz) and the human Derlin1-TMEM129 complex (yellow/blue). The lateral gates of the rhomboid proteins are in red. The lower panel shows an overlay of the two structures, based on alignment of the rhomboid proteins Derlin1 and Der1. The lateral gates of the proteins are indicated by stars.

The structure shows three copies of the TMEM129-Derlin1 heterodimer, with the Derlin1 molecules localized at the center and TMEM129 on the outside (Fig. 1A-C). As expected for a member of the rhomboid family, each Derlin1 molecule has six TMHs, with TMH2 and TMH5 forming the lateral gate (Fig. 1D). A cytosolic loop between TMH4 and TMH5 sits in front of the lateral gate and will be referred to as “gating loop” (Fig. 1D). The lateral gates of the three Derlin1 molecules face a central region of low density, which is evident from a deep invagination of the detergent micelle (Fig. 1B). Derlin1 alone or in complex with the ATPase p97 forms tetramers or hexamers, again with low density at the center ^45–47^, but these oligomeric states would not allow TMEM129 binding because of steric clashes (Fig. S2D,E). Each Derlin1-TMEM129 heterodimer is tilted with respect to the membrane plane (Fig. 1C), as in the structures of Derlin1 alone ^46^.

The ubiquitin ligase TMEM129 has three interacting TMHs and a cytosolic domain that we designate as pleckstrin homology (PH)-like domain because of its structural similarity with the unconventional PH domain of the Rtt106 protein (Fig. 1E; Fig. S3A). The ligase sits on the backside of Derlin1, opposite of the lateral gate (Fig. 1F). This arrangement is drastically different from how the yeast ligase Hrd1 binds to the Derlin1 homolog Der1 (Fig. 1F). TMEM129 makes limited contact with Derlin1 within the membrane through a few residues of TMH1 (Fig. 1F). No perturbation of the detergent micelle is seen at this interface. Thus, TMEM129, in contrast to Hrd1, does not seem to form a conduit for protein translocation across the membrane.

Instead of interacting within the membrane, TMEM129 binds Derlin1 mostly through two interfaces on the cytoplasmic side (Fig. S3B). One interface involves both the PH-like domain and a helical extension of TMH1 of TMEM129 (interface 1), which contact the cytosolic ends of TMH4 and TMH5 of Derlin1. The second interface involves only the PH-like domain of TMEM129 (interface 2) and makes contact with the cytosolic end of TMH6 of Derlin1. Deletion of the PH-like domain, point mutations at interface 1 (N24R, D202R), or extension of TMH1 by 4 residues (TMH1+4) so that the contacting residues are shifted, reduced or abolished the association (Fig. S3C; D). A point mutant in Derlin1 at interface 1 (R138E) also diminished the interaction (Fig. S3E). Both interfaces are different in Derlin2, which does not bind to TMEM129, but is otherwise quite similar to Derlin1 (Fig. S3F). Accordingly, replacing residues in interface 1 or 2 of Derlin1 with those of Derlin2 abolished the interaction with TMEM129 (Fig. S3E). Moreover, grafting both interfaces of Derlin1 into Derlin2 restored the interaction with TMEM129 (Fig. S3G). These results suggest that the distinct interfaces of the Derlin proteins with TMEM129 are one reason why only Derlin1 causes HC degradation.

### The RING finger of TMEM129 is positioned by interaction with Derlin1

For structure determination, TMEM129 was expressed without its RING-finger domain, as its inclusion reduced the expression level even when it contained inactivating mutations (data not shown). However, AlphaFold3 predicts that the RING-finger is positioned above the lateral gate of Derlin1 (Fig. 2A; Fig. S4A). Specifically, a segment of Derlin1 close to its C terminus (amino acids 215-230) is predicted to position the RING finger by interacting with a preceding helix as well as with a TMEM129-specific loop between the canonical cysteines of the RING finger domain (Fig. 2B; C). These sites are distant from the conserved interaction site of the RING finger with the E2 enzyme.

**Figure 2.**
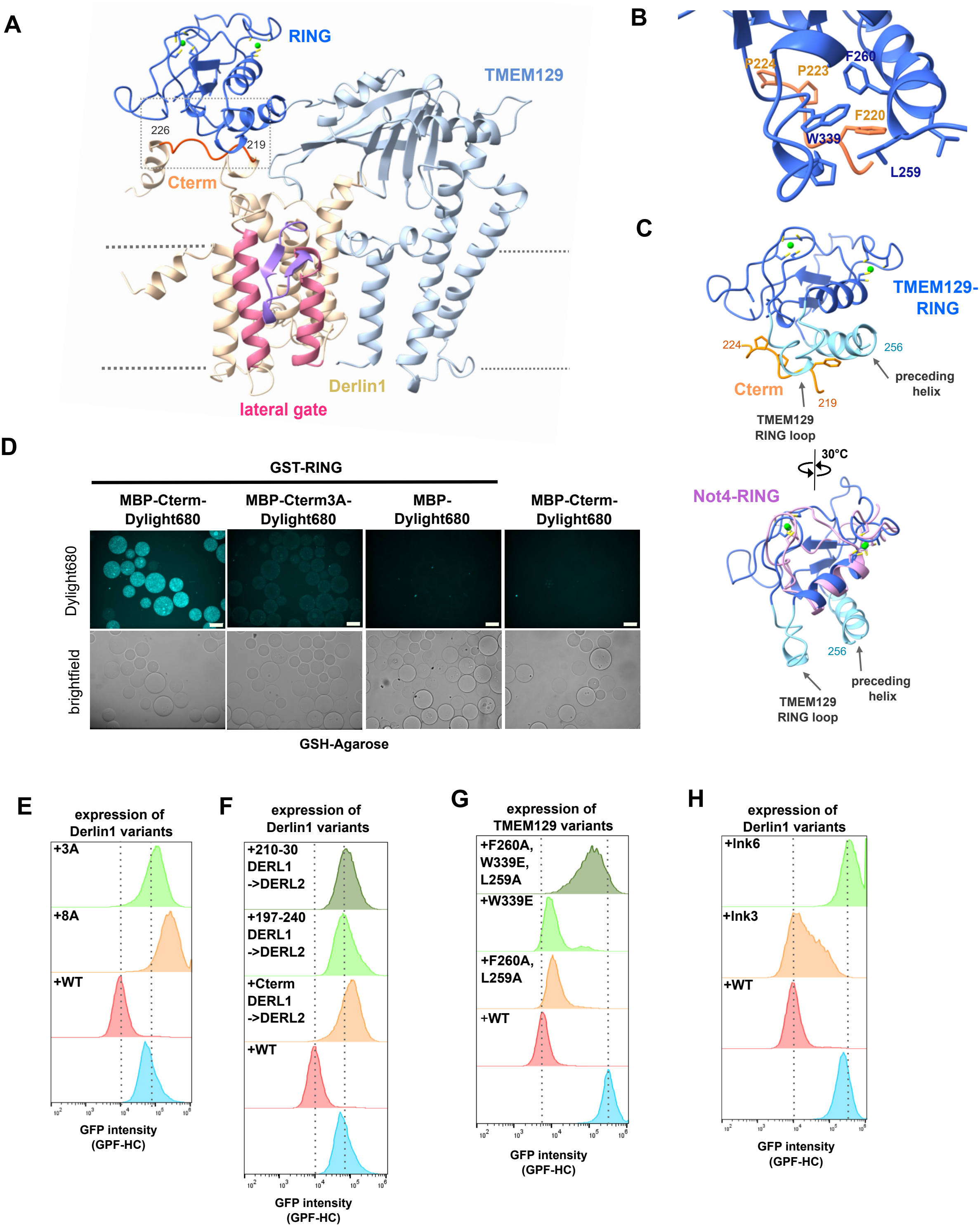
Positioning of TMEM129’s RING finger domain over Derlin1. (A) AlphaFold3 model of the Derlin1-TMEM129 complex. Shown is a cartoon of one protomer, with the RING finger of TMEM129 in dark blue and bound Zn^2+^ in green. The interacting C-terminal segment of Derlin1 (Cterm) is in orange. (B) Magnified view of the box in (A). Shown are interacting residues of the TMEM129 RING finger and Cterm. (C) Overlay of the RING fingers of TMEM129 (blue) and the ubiquitin ligase Not4 (pink; PDB code 1E4U). TMEM129 differs from Not4 in containing a RING loop and a helix preceding the RING domain. (D) A GST fusion of the TMEM129 RING-finger domain (GST-RING) was bound to GSH agarose beads and incubated with Dylight680-labeled MBP-Cterm. Controls were performed with MBP, a mutant in Cterm (3A), and in the absence of GST-RING. After a brief wash, the beads were analyzed by fluorescence and brightfield microscopy. Cterm3A carries the following changes: F220A; P223A; P224A. (E) Flow-cytometry analysis of GFP-HC in Derlin1 knockout cells expressing US11 and mCherry-taged Derlin1 mutants in its Cterm. Mutant 8A: residues 219-226 mutated to alanine. Derlin1-mCherry expression levels are shown in **Fig S4E**. (F) As in (E), but for Derlin1 (DERL1) mutants in which the indicated segments were replaced by the corresponding regions of Derlin2. Derlin1-mCherry expression levels are shown in **Fig S4F**. (G) As in (E), but expressing TMEM129 variants in US11- and GFP-HC-expressing cells lacking TMEM129. Derlin1-mCherry expression levels are shown in **Fig S4G**. (H) As in (E), but with Derlin1 variants in which the distance between the membrane-embedded domain and Cterm was extended by 3 or 6 amino acids (lnk3 or lnk6). Derlin1-mCherry expression levels are shown in **Fig S4F**.

To test the predicted interaction, we purified a GST fusion of the RING-finger domain (Fig. S4B) and bound it to GSH agarose beads. The beads were incubated with a fluorescently labeled fusion protein consisting of maltose binding protein (MBP) and the C-terminal segment of Derlin1 (Cterm) (Fig. S4B). After a brief washing step, the beads were analyzed in a fluorescence microscope (Fig. 2D). The results show that Cterm bound to the beads, in contrast to MBP alone or a Cterm mutant (3A) in which interacting residues of the Derlin1 segment were altered (F220A; P223A; P224A). The functional relevance of the predicted interaction was tested with a flow-cytometry assay in which the expression of a GFP-fusion of HLA-A2 (GFP-HC), the HC most downregulated by US11 ^6,48^, is measured ^37,38^. In the absence of Derlin1 (Derlin1 KO cells), GFP-HC was highly expressed even in the presence of US11 (Fig. S4C; second panel from the top). As expected, the expression level was drastically reduced when mCherry-tagged wild-type Derlin1 was co-expressed (Fig. S4C, upper panel). In contrast, mutants at the predicted interface with TMEM129’s RING domain (mutant 3A or mutant 8A, in which residues 219-226 were mutated to alanine, did not downregulate GFP-HC (Fig. 2E, S4E). Derlin2 differs from Derlin1 in the interacting segment (Fig. S4D), and indeed replacement of this segment or of the entire C-terminal region with the corresponding region of Derlin2 rendered the protein inactive (Fig. 2F, S4F). We also mutated predicted interacting amino acids of TMEM129’s RING domain. Single point mutations had little effect, but a triple mutant was essentially inactive (Fig. 2G, S4G). The interaction with Derlin1’s C-terminal region is likely important to position the RING-finger: when the distance between the membrane-embedded Derlin1 domain and the following C-terminal region was extended by unstructured segments of 3 or 6 amino acids (lnk3 or lnk6), Derlin1 function was progressively impaired (Fig. 2H, S4H). All mutations at the RING-finger/Derlin1 interface did not affect the interactions of Derlin1 with either TMEM129 or US11 (Fig. S4I). Taken together, these results suggest that Derlin1 uses its C-terminal segment to position the RING finger of TMEM129 above its lateral gate.

### A flexible loop in front of the lateral gate regulates Derlin1 function

A comparison with the bacterial rhomboid protein GlpG ^17,49^ shows that Derlin1’s lateral gate is open in our structure (Fig. 3A). The opening is due to a shift of the gating helix TMH5. AlphaFold predicts not only an open lateral gate for Derlin1, but also for the yeast homolog Dfm1. In contrast, closed gates are predicted for Derlin2, Derlin3, and yeast Der1 (Fig. S5A), suggesting that Derlin1 homologs fall into two classes (see below).

**Figure 3.**
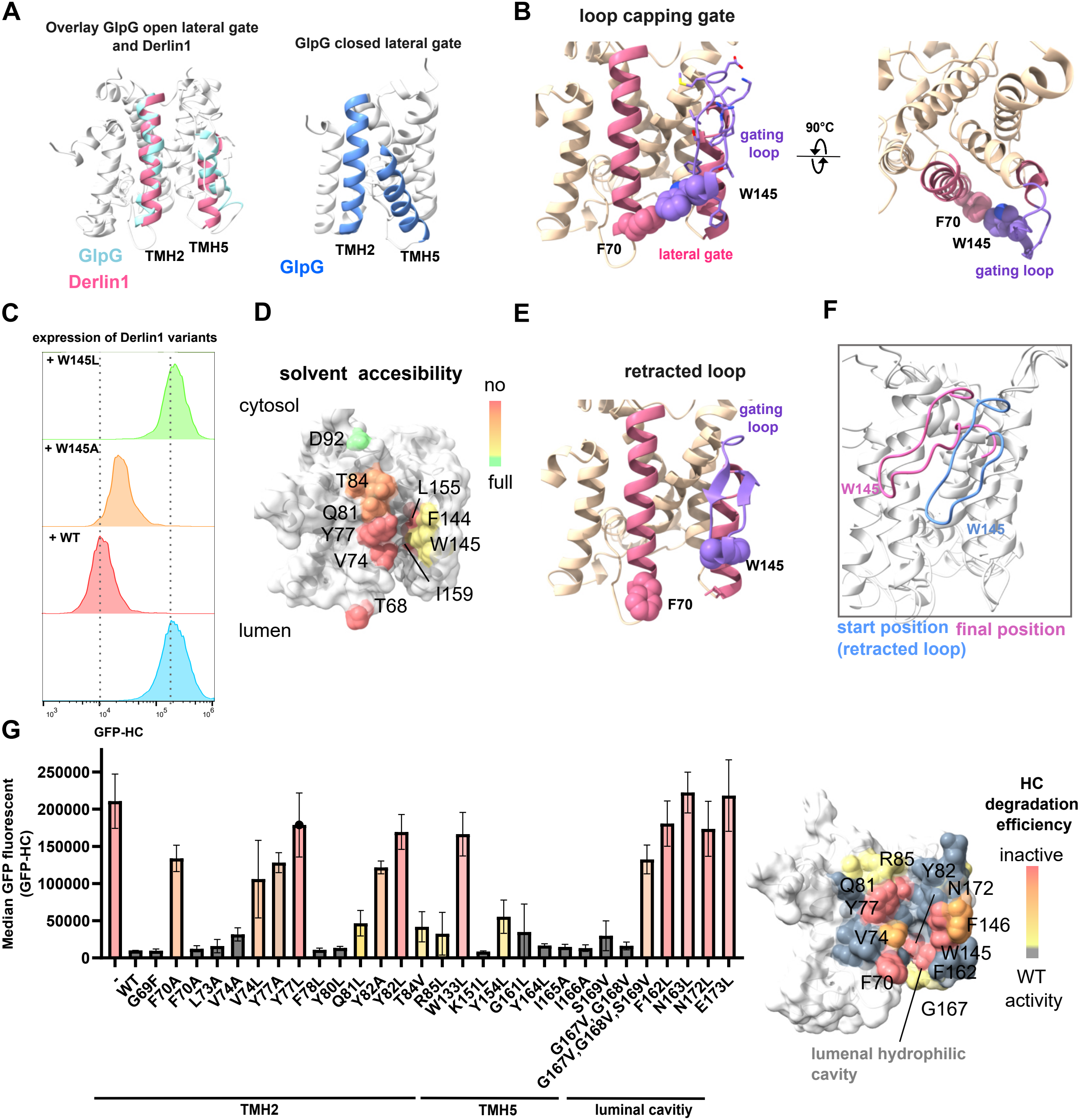
Derlin1’s gating loop occupies different positions. (A) The left panel shows an overlay of cartoon models of Derlin1 and the E. coli rhomboid protease GlpG with an open lateral gate (PDB code 2NRF). The lateral gate helices TMH2 and TMH5 of Derlin1 and GlpG are shown in red and cyan, respectively. The right panel shows GlpG with a closed lateral gate (in blue; PDB code 2IC8). (B) Model of Derlin1 with the gating loop in front of the lateral gate, shown in two views. The lateral gate helices are highlighted in red and the gating loop in purple. Residues F70 and W145 form the seal and are shown in calotte presentation. (C) Flow-cytometry analysis of GFP-HC in Derlin1 knockout cells expressing US11 and mCherry-tagged Derlin1 variants in the gating loop. Derlin1-mCherry expression levels are shown in **Fig S5B**. (D) Summary of solvent accessibility of Derlin1 residues. Cysteines were introduced into the gating helices TMH2, TMH5, or the gating loop of HA-tagged Derlin1 (Derlin1-HA). Membranes containing these mutants were incubated with 5kDa maleimide-PEG, and the samples were subjected to SDS-PAGE and immunoblotting with HA antibodies (see **Fig. S5E**). The modification efficiency was quantified. Fully accessible residues are shown in green, non-accessible amino acids in red. (E) As in (B), but with the gating loop retracted. (F) Molecular dynamics simulation of the movement of the gating loop. During the simulation, the gating loop moved from a retracted position (blue) to a gate-capping position (pink). (G) Effect of mutations in the lateral gate and luminal cavity of Derlin1 on the cellular levels of GFP-HC. Cells expressing the indicated variants of mCherry-tagged Derlin1 together with US11 were subjected to flow-cytometry. For each experiment, 30,000 cells were analyzed (N>3; error bars show standard deviation) (see **Fig. S6C**). The right panel summarizes the results. The effect of residues on HC degradation is shown by the color scale on the right

The lateral gate of Derlin1 contains hydrophilic residues and tyrosines, which together form a canyon that is shielded from the lipid environment by the “gating loop” between TMH4 and TMH5. This loop has Trp145 at its tip, which sits in front of the gate, close to TMH2 residue Phe70 (Fig. 3B; S5B). The loop is located within the membrane despite containing several hydrophilic residues.

The gating loop is functionally important. Mutation of W145 to L inactivates Derlin1, as shown by measuring US11-dependent HC degradation by flow cytometry; US11 binding was not affected (Fig. 3C; S5C,D). Mutation of W145 to A and of F146 to L also reduced Derlin1’s activity, whereas the mutation of other loop residues had no effect (Fig. S5 E,F). W145 is missing in the analogous loop of Derlin2 (Fig. S5G), and indeed deleting this residue or replacing Derlin1’s loop with that of Derlin2 inactivated Derlin1 (Fig. S5I,J). Interestingly, however, the activity of the W145 deletion mutant could be restored if the following F residue (F146 in the wild-type protein) was converted to Y (Fig. S5J). The resulting loop sequence now resembles that of Derlin1’s yeast homolog Dfm1 (Fig. S5G), suggesting that the Dfm1 loop functions in an analogous manner to that of Derlin1. Taken together, these results suggest that a functional gating loop requires either a Trp or a Tyr close to its tip.

The gating loop of Derlin1 seems to transition between a position within the membrane and the cytosol. Our cryo-EM analysis identified two particle class in which the gating loop residues, especially W145, have moved away from the open lateral gate (Fig. 3E, Fig. S2B;C, Fig S5B). The mobility of the gating loop is also supported by experiments in which we determined the accessibility of introduced cysteines to a membrane-impermeable modification reagent (PEG-Mal) (Fig. 3D; Fig. S6A), taking advantage of the fact that the endogenous cysteines are resistant to modification. A cysteine replacing W145 could be modified, although not quite as efficiently as a cytosolically exposed residue (D92). In contrast, several residues in the TMHs were inaccessible. Additional evidence for the mobility of the gating loop comes from molecular dynamics simulations (Fig. 3F; Fig. S6B). When the simulation was started with the loop in its retracted position, over time the loop moved into a gate capping position, reaching a state resembling one of the cryo-EM classes (Fig. S6B). The position of the gating loop, its flexibility, and its functional importance suggest that it might regulate the access to the open lateral gate.

We next tested the functional importance of residues that line the lateral gate and become exposed to the interior of the membrane when the gating loop moves away. The gate helix TMH2 contains several Y and a Q residues within the membrane, which is an unusual position for these amino acids. Most of these residues are important for Derlin1’s function, as shown by systematic mutagenesis of TMH2 residues (Fig. 3G; Fig. S6C). TMH5 is unusually short and ends in a luminal cavity that contains residues N163, E173 and N177. Most of these residues are important for HC degradation (Fig. 3G; Fig. S6C), indicating that Derlin1 function requires the exposure of hydrophilic residues to the membrane interior.

### US11 interacts with the lateral gate of Derlin1

Given the mechanism of substrate recognition in other rhomboid family members (Baker et al., 2007; Wang et al., 2006; Wu et al., 2006), it seemed possible that US11 binds to Derlin1’s lateral gate. Indeed, mutation of a residue in the lateral gate (Y77L) reduced the binding of US11 (Fig S6D). Mutations positioned deeper inside the lateral gate had no effect on US11 binding. To further test US11 binding to Derlin1’s lateral gate, we used disulfide crosslinking. A single cysteine incorporated into the TMH of US11 at positions 188 could be crosslinked to a cysteine introduced into the gate loop (W145). Crosslinks were also observed with a cysteine at position 193 of US11 and a cysteine in the lateral gate helix (Y77C) (Fig. 4A; Fig. S7A). In contrast, a cysteine incorporated at position 191 of US11 did not crosslink. An interaction of US11’s TMH with Derlin1’s lateral gate is also supported by molecular dynamics simulations, which show that the gating loop retracts to accommodate the TMH in the open lateral gate (Fig. 4B), reaching a conformation nearly identical to our particle class with retracted gating loop (Fig. S7B).

**Figure 4.**
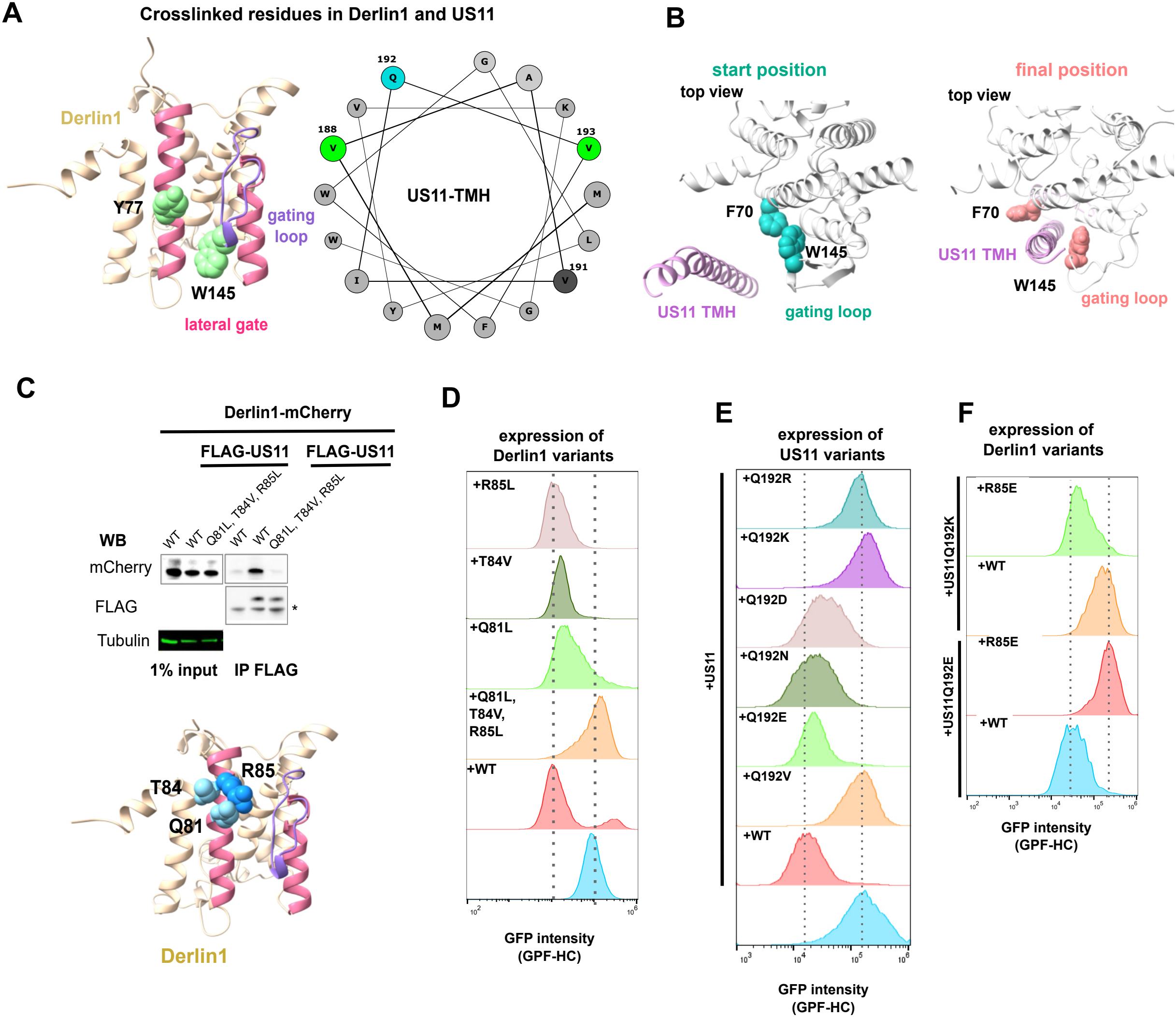
US11 binds to Derlin1’s lateral gate. (A) Disulfide crosslinking between a cysteine introduced into the TMH of US11 and a cysteine introduced into either the lateral gate (Y77) or the gating loop (W145) of Derlin1. The actual crosslinking data are shown in **Fig. S7A**. The cartoon model shows the crosslinking positions in Derlin1, the helical wheel the crosslinking positions 188 and 193 in the TMH. Residue Q192 was previously shown to be important for the interaction ^33^ . (B) Molecular dynamics simulation of the binding of US11 (purple) to Derlin1 (grey). The simulation was started with the gating loop in the gate-capping position and US11 outside the gate (left panel; F70 in the gate and W145 in the gating loop are shown in calotte presentation in green). During the simulation, the loop retracted and US11 moved into the gate (right panel; F70 and W145 in pink). (C) Interaction of US11 with Derlin1 carrying mutations in TMH2. Cells stably expressing FLAG-tagged US11 were transfected with Derlin1-mCherry. The samples were subjected to immunoprecipitation with FLAG antibodies, following by SDS-PAGE and immunoblotting for FLAG and mCherry. The star indicates a non-specific band. FLAG-US11 could not be detected in the input because of low expression. The lower panel shows the position of the mutated residues in a cartoon model of Derlin1. (D) Flow-cytometry analysis of the GFP-HC in Derlin1 knockout cells expressing US11 and mCherry-Derlin1 with the indicated mutations in TMH2. Derlin1-mCherry expression levels are shown in **Fig. S7C**. (E) As in (E), but with wild-type cells expressing mCherry-tagged US11 with the indicated mutations in its TMH. mCherry-US11 expression levels are shown in **Fig. S7E**. (F) As in (D), but with expression of the indicated Derlin1 and US11 variants. Derlin1-mCherry expression levels are shown in **Fig. S7F**.

Mutagenesis showed that both the lateral gate of Derlin1 and the TMH of US11 are important for the interaction. Mutations introduced into the gating helix TMH2 (Q81L/T84V/R85L) abolished the interaction with US11 (Fig. 4C) and the degradation of HC (Fig. 4D, Fig S7C). The TMH of US11 cannot be replaced by several tested TMHs that contain hydrophilic residues and are derived from proteins targeted to other ubiquitin ligases (Fig. S7D). Some mutations of US11’s TMH also compromise HC degradation. This includes the previously reported Q192V mutation ^33,50^ and changes of the same residue to positively charged amino acids (Fig. 4E; Fig. S7E). Much milder phenotypes were observed with mutations to uncharged hydrophilic or negatively charged amino acids. We hypothesized that the effect of positively charged residues is due to electrostatic repulsion from the lateral gate of Derlin1. Consistent with this idea, mutating R85 in the gating helix TMH2 to D restored the activity of the positively charged US11 mutant (Fig. 4F, Fig. S7F). Conversely, a negatively charged US11 mutant that was active with wild-type Derlin1 was inactive in the presence of Derlin1 R85E.

US11 is not solely recognized by Derlin1 through its TMH. A short luminal segment preceding the TMH seems to contribute to the interaction, as point mutations in this segment disrupt the binding of US11 to Derlin1 (Fig. S8A) and render US11 inactive in HC degradation (Fig. S8B). Furthermore, this segment is required for the specificity of TMEM129-dependent protein degradation: an artificial single-pass protein containing only the TMH of US11 is degraded regardless of the presence of TMEM129 but is specifically degraded in TMEM129-containing cells when it also contains this luminal segment (Fig. S8C). Taken together, these results suggest that US11 binds in a specific manner to the lateral gate of Derlin1.

### Derlin1 induces US11 oligomerization

In our structure, the lateral gates of Derlin1 are located at the center of the trimer and are therefore inaccessible to US11. We therefore wondered if US11 might bind Derlin1 as a monomer and then induce its trimerization. To test this idea, we introduced acidic residues into TMH2 and TMH5 at the interface between two Derlin1 protomers (L73E and F162E, respectively) (Fig. 5A); the two negative charges should repel one another and favor the dissociation of trimers into monomers. The mutant was indeed compromised in trimer formation, as shown by disulfide crosslinking experiments, in which we mutated two additional residues at the interface into cysteines (G69C and I165C) and induced the formation of disulfide-linked oligomers by the addition of an oxidant (Fig. 5B). The L73E/F162E double mutant was also inactive in mediating HC degradation, in contrast to the single point mutants (Fig. 5C, S8D), but could still bind US11 (Fig. 5D). To test whether US11 induces Derlin1 trimerization, we expressed the double-cysteine Derlin1 mutant (G69C/I165C) together with increasing levels of US11 and added an oxidant to intact cells (Fig. 5E). In addition, a non-degradable HC variant (nodeg) was used, which further elevates the level of US11 ^38,40^. The results show that US11 indeed induces the formation of disulfide-linked Derlin1 oligomers. Together, these experiments support the idea that US11 recruits HC to monomeric Derlin1, and then induces oligomerization.

**Figure 5.**
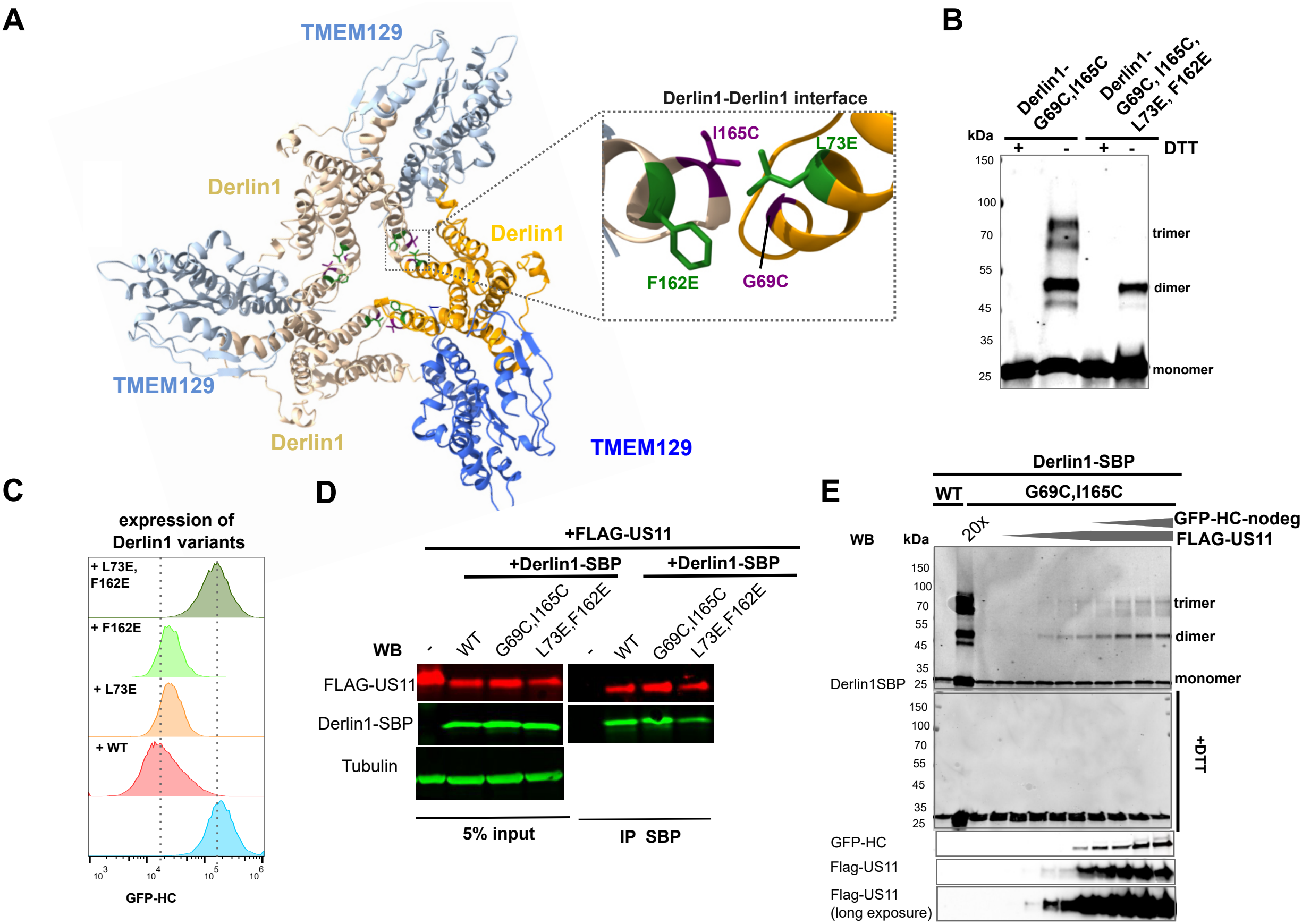
US11 induces Derlin1 trimerization. (A) Cartoon model of the trimeric Derlin1-TMEM129 complex. The interface between two Derlin1 molecules (dotted box) is shown in a magnified view on the right. Mutated residues are highlighted in green and positions used to introduce cysteines in purple. (B) Trimer formation was tested by disulfide crosslinking. Purified membranes containing the indicated SBP-tagged Derlin1 mutants were incubated with the oxidant diamide and analyzed by non-reducing SDS-PAGE and immunoblotting for SBP. (C) Flow-cytometry analysis of the expression of GFP-HC in Derlin1 knockout cells expressing US11 and mCherry-Derlin1 with the indicated mutations in the Derlin1-Derlin1 interface. Derlin1-mCherry expression levels are shown in **Fig. S8D**. (D) Interaction between FLAG-US11 and Derlin1-SBP variants carrying mutations at the Derlin1-Derlin1 interface. The samples were subjected to immunoprecipitation with SBP antibodies and analyzed by SDS-PAGE followed by immunoblotting for FLAG and SBP. Blotting for tubulin served as a loading control. (E) Wild-type cells were transfected with either a low or high (20x) amount of DNA coding for Derlin1-SBP containing cysteines at the Derlin1-Derlin1 interface. Where indicated, the cells were transfected with increasing amounts of DNA coding for FLAG-US11 or non-degradable GFP-HC that lacks lysines in the cytosolic tail (GFP-HC-noK). The cells were treated with the oxidant diamide to induce disulfide bond formation. The samples were analyzed by non-reducing or reducing (+DTT) SDS-PAGE and immunoblotting for SBP, GFP, and FLAG.

### Derlin1 belongs to a ubiquitous class of oligomerizing rhomboid proteins

Derlin1 differs from Derlin2 and Derlin3 in its ability to form oligomers. In agreement with previous cryo-EM structures, Derlin1 formed oligomers when expressed alone: the SBP-tagged purified protein eluted in SEC at high molecular weight (Fig. 6A). In contrast, the homolog Derlin3 eluted as a monomer, and Derlin2 displayed two peaks that both ran at smaller molecular weights than Derlin1 (Fig. 6A). Consistent with these results, AlphaFold gives reasonable scores for Derlin1 trimers (ipTM 0.62; Fig. S9A), whereas the scores are low for Derlin3 (ipTM 0.44; Fig. S9B) and marginally higher for Derlin2 (ipTM 0.55; Fig. S9C). A similar distinction is seen with the yeast homologs Der1 and Dfm1: the purified proteins eluted as monomers and oligomers, respectively (Fig. 6A), in agreement with AlphaFold predictions (trimer scores of ipTM 0.27 and ipTM 0.66, respectively; Figs. S9D;E). Consistent with Derlin2 being mostly monomeric, it strongly interacted with the ubiquitin ligase Hrd1/SYVN1 (Fig. 6B), likely in an analogous way as the yeast homolog Der1 associates with Hrd1 ^19^. In contrast, Derlin1 interacted only weakly with Hrd1/SYVN1. Consistent with Dfm1 also forming oligomers, it does not associate strongly with Hrd1 ^51,52^.

**Figure 6.**
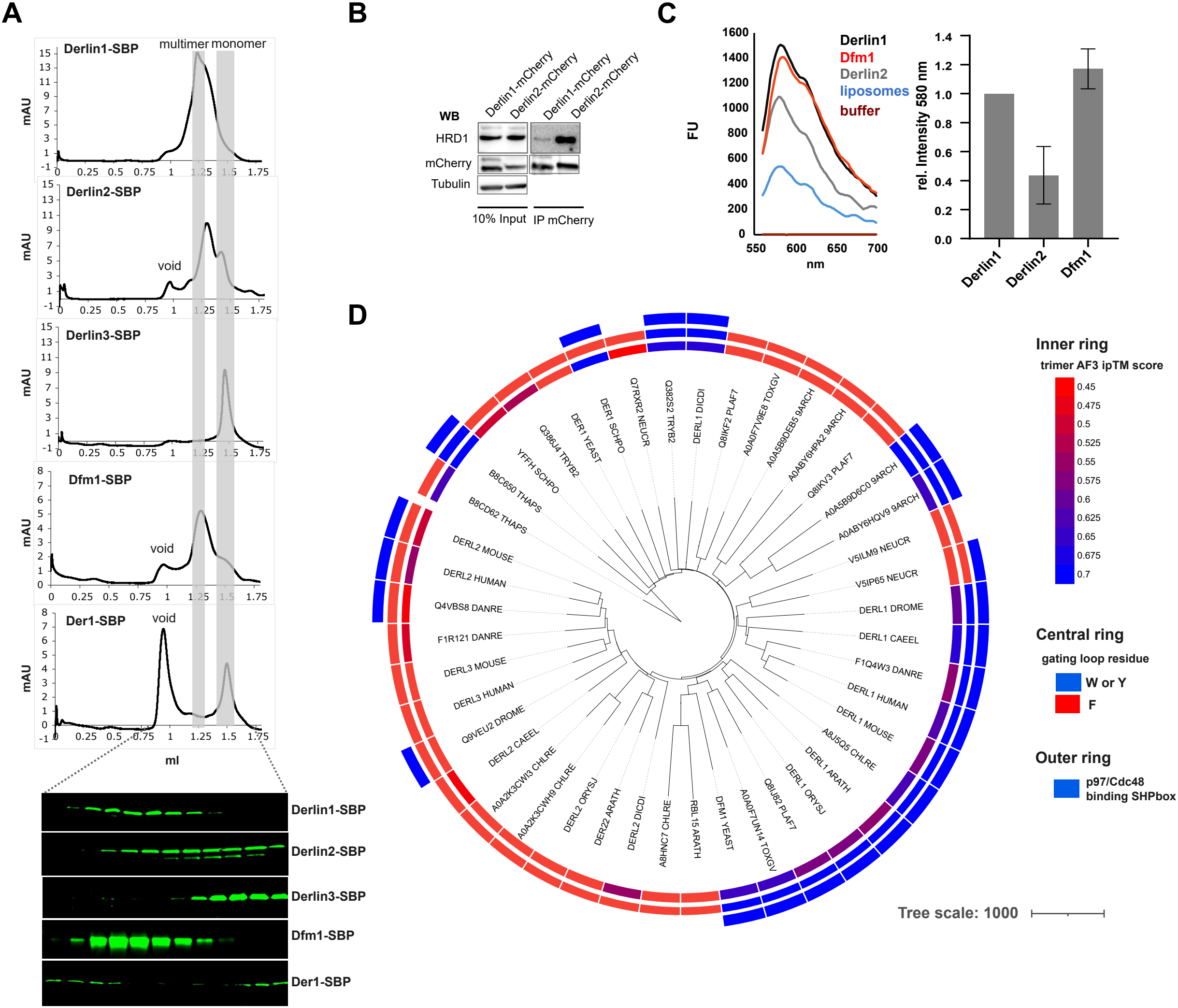
Monomeric and oligomeric Derlin family proteins. (A) SBP-tagged human Derlin1-3, S. cerevisiae Der1, or S. cerevisiae Dfm1 were expressed in HEK293FreeStyle cells. The proteins were purified by affinity-chromatography on a streptavidin column, followed by SEC. Fractions were analyzed by SDS-PAGE and immunoblotting for SBP. The fractions indicated in grey correspond to oligomeric and monomeric species. (B) mCherry-tagged Derlin1 or Derlin2 were expressed in wild-type cells. Cell lysates were subjected to immunoprecipitation with mCherry antibodies and analyzed by SDS-PAGE, followed by immunoblotting with Hrd1/SYVN1 and mCherry antibodies. Blotting for tubulin served as a loading control. (C) Purified Derlin1, Derlin2, or Dfm1 were reconstituted into proteoliposomes (see **Fig. S9F)**. The samples were incubated with merocyanin 540 and the fluorescent emission spectrum was recorded (left panel). The fluorescence at 580 nm is expressed relative to that of Derlin1 (right panel). (D) Derlin family proteins fall into two distinct classes. The evolutionary tree shows selected species from eukaryotes and Asgard archaea. The proteins were analyzed by Alphafold3 for their potential to form trimers. The inner circle shows the ipTM score with the scale on the right. The second ring shows whether the gating loop contains a Tyr/Trp or Phe (blue and red rectangle, respectively). The outer ring shows the presence of a p97/Cdc48 binding SHP-box motif (blue rectangle).

To provide evidence that the oligomerizing Derlin homologs have a thinned and distorted lipid bilayer at their center, we reconstituted Derlin1, Derlin2, or Dfm1 into proteoliposomes and added the dye merocyanine 540; the fluorescence of this dye increases when it binds to disordered, loosely packed bilayers ^53,54^. Indeed, Derlin1 and Dfm1 increased the fluorescence whereas Derlin2 had only a small effect (Fig. 6C; Fig. S9F).

Which sequence features distinguish the Derlin classes? One determinant is the presence of a W or Y close to the tip of the gating loop. The presence of these aromatic residues in eukaryotic Derlin proteins correlates well with their propensity to form AlphaFold-predicted trimers (Fig. 6D). Furthermore, with few exceptions, all analyzed species have at least one Derlin1-like protein that has a W or Y residue in the gating loop and is predicted to form a trimer, and at least one Derlin2/3-like protein that lacks these residues and is predicted to form a monomer (Fig. S10A). In addition to the loop tip residues, the two Derlin classes differ in their gating helix TMH2: Derlin1-like proteins generally contain multiple Y and W residues and have a less hydrophobic TMH2 (Fig. S10B). Consistent with the sequence analysis, mutations that convert the characteristic residues of Derlin1’s TMH2 and gating loop into those of Derlin2 destabilize Derlin1 oligomers (Fig. S9G) and reduce the distortion of the lipid bilayer in reconstituted liposomes (Fig. S9H). Interestingly, all Derlin1-like proteins, in contrast to those related to Derlin3 and Der1, contain a SHP box motif that binds to the cytosolic ATPase p97 or the yeast homolog Cdc48 (Fig. 6D; Fig. S10A).

Surprisingly, trimeric Derlin1-like rhomboid proteins are also predicted for some archaeal species that are closely related to eukaryotes (Fig. S10A). These proteins lack a SHP box, but contain an N-terminal domain that is predicted to interact with a p97/Cdc48-related AAA ATPase (Fig. S10C). The archaeal proteins may thus be precursors of the Derlin1-like eukaryotic proteins.

Taken together, these results suggest that the Derlin family proteins fall into two conserved structural classes. One includes Derlin1 and Dfm1, which have open lateral gates flanking a hydrophilic canyon (Fig. S5A), form oligomers with a central thinned lipid bilayer region (Fig. 6A;C), and do not strongly interact with Hrd1 (Fig. 6B). The other class includes Derlin2, Derlin3, and Der1, which have closed lateral gates, are mostly monomeric, and interact with Hrd1.

## Discussion

Based on our results and those in the literature, we propose a model for the US11-dependent degradation of HC (Fig. 7). US11 first binds HC by interactions in the ER lumen (stage 1) ^34,40^. The HC is probably captured before it associates with the light chain of the MHC class I complex ^33^. The US11-HC complex is then recruited to the Derlin1-TMEM129 complex (stage 2) ^34,35,37,38^; US11 binds through its TMH to the lateral gate of a Derlin1 monomer after displacement of Derlin1’s gating loop. This interaction brings the cytosolic tail of HC close to the RING finger domain of TMEM129, allowing its polyubiquitination (stage 3). US11 also induces trimer formation of Derlin1, either before or after polyubiquitination (the latter possibility is shown in Fig. 7) (stage 4). Because of spatial constraints, it is likely that only one US11 molecule binds to the Derlin1 trimer. The luminal domain of HC is next translocated through the thinned membrane region at the center of the trimer (stage 4), a process requiring the pulling force of the p97 ATPase ^41^. Finally, the protein is transferred to the 26S proteasome and degraded ^6^.

**Figure 7.**
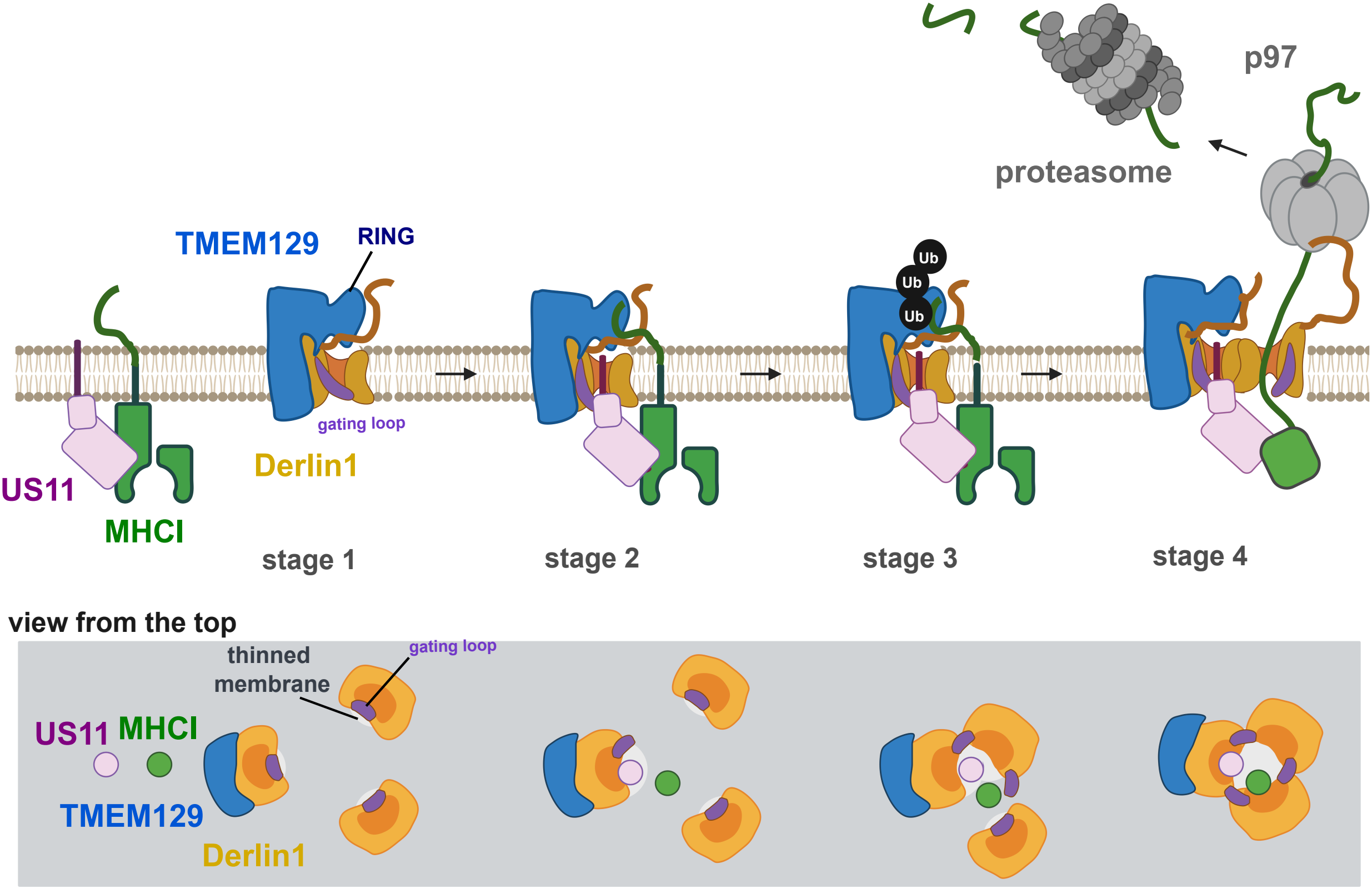
Model of US11-mediated degradation of MHC-I heavy chain. The upper panel shows side views of schemes depicting different stages of US11-dependent degradation of HC. The TMH of US11 is colored in dark purple. Ub, ubiquitin. The lower panel shows top views of the Derlin1-TMEM129 complex at the different stages. See text for details.

The binding of US11’s TMH to the lateral gate of Derlin1 is similar to how other rhomboid proteins recognize their substrates. However, substrate access to Derlin1’s lateral gate is regulated by the cytosolic gating loop, whereas in proteolytically active rhomboids substrate entry seems to be determined by movement of the gating helices and displacement of a long luminal loop ^16,55–58^; this loop is essentially missing in the Derlins. The US11-Derlin1 interaction also seems to be more specific than substrate binding to other rhomboid proteins. For example, the proteolytically active rhomboid proteins or the yeast Der1/Hrd1 complex involved in ERAD seem to have less stringent requirements for specific amino acids in the TMHs of their substrates ^57,59–62^. The specificity of the US11-Derlin1 interaction likely explains why the degradation of HC is much faster than normal ERAD ^6^.

How exactly US11 promotes Derlin1 oligomerization remains unclear. One possibility is that US11 binding to the lateral gate of Derlin1 displaces the gating loop, which would expose a cluster of hydrophilic residues and tyrosines to the hydrophobic lipid environment. Oligomerization would shield these residues from the lipid and thus generate an energetically more favorable state. The mechanism by which the luminal domain of HC crosses the ER membrane is a variation of that used by misfolded luminal ER proteins in ERAD. In yeast, luminal ERAD substrates move through a locally thinned membrane region generated at the interface between the multi-pass ubiquitin ligase Hrd1 and its partner Der1 ^19^. A similar mechanism might be used in mammals by the mammalian Hrd1 homolog SYVN1 ^63^, which can associate with Derlin2 or Derlin3 ^26,64,65^. In contrast, the ubiquitin ligase TMEM129 does not form a conduit for the translocation of the luminal HC domain, consistent with it having only three TMHs that do not obviously thin the membrane. The conduit is instead formed by Derlin1. TMEM129 positions its RING finger domain over the lateral gate of Derlin1, thus converting it into a quasi-ubiquitin ligase. Endogenous substrates of the TMEM129-Derlin1 complex, would replace US11 but otherwise be recruited and polyubiquitinated in a similar manner as HC. Some mammalian ubiquitin ligases involved in ERAD, such as RNF5 and RNF185 ^7^, also possess an insufficient number of TMHs to form a conduit across the membrane; like TMEM129, they might instead “lend” their RING fingers to interacting components that mediate substrate recognition and translocation.

The propensity to form oligomers seems to determine how Derlin homologs interact with a ubiquitin ligase. Rhomboids that present a closed lateral gate and prefer the monomeric state, such as Derlin2, Derlin3, and Der1, can readily interact through their lateral gate with multi-pass ubiquitin ligases such as Hrd1, thus generating a thinned membrane region in between them. In contrast, Derlin1, presenting an open lateral gate, forms multimers in which the lateral gates are inaccessible, precluding Hrd1 interaction. Instead, a thinned membrane region is formed at the center of the assembly that would allow the translocation of the large folded luminal HC domain and the attached N-glycan. The binding of US11’s TMH to the lateral gate and the interaction of the luminal domains of US11 and HC would place the TMH segment of HC into the center of the Derlin1 trimer, whose distorted lipid bilayer would lower the energy barrier for moving HC into the cytosol. Without Derlin1 oligomerization, the lateral gate would be occupied by US11 and there would be no conduit for HC through the membrane.

The oligomeric state of Derlin1 might be an energetically unfavorable state that is only attained at high concentrations or when induced by US11 or endogenous substrates. Our Derlin1-TMEM129 structure indicates that each heterodimer sits in the membrane in a tilted manner, in contrast to Der1 in the Hrd1 complex, which is oriented perpendicular to the membrane plane. A tilted orientation of membrane proteins is also observed in other cases, such as the TOM dimer in the outer mitochondrial membrane ^66^ and human signal peptide peptidase in the ER membrane ^67^.

Our analysis identified a number of oligomeric Derlin family proteins in diverse organisms, including Dfm1 in yeast. These homologs are predicted to have open lateral gates, Derlin1-like gating loops, hydrophilic canyons and binding sites for p97/Cdc48. Our data indicates that these structural features might enable the oligomeric Derlin proteins to move polypeptides into the cytosol independently of a dedicated Hrd1-type channel, as has been shown for Dfm1^30,32^. Polyubiquitination of the substrate is probably required, but is not generally performed by TMEM129 or a homolog, as these do not exist in most eukaryotes. Most analyzed organisms contain at least one member of the oligomeric and one member of the monomeric Derlin family. Taken together, our results indicate that oligomerizing Derlin family proteins are widespread and evolutionary conserved. This points to a ubiquitous branch of protein quality control that is mechanistically distinct from that involving monomeric Derlin family members in canonical ERAD.

## Acknowledgements

A.K.P. acknowledges the European Molecular Biology Organization (EMBO) for postdoctoral fellowship support (ALTF1066-2021) and Human Frontier Science Program (HFSP) Postdoctoral Fellowship (Fellowship Award Number LT0012/2022-L , DOI: https://doi.org/10.52044/HFSP.LT00122022-L.pc.gr.153988). T.R. acknowledges NIGMS grant (R01 GM052586). T.R. is a Howard Hughes Medical Institute Investigator. The authors thank Paul Lehner and Dick van den Boomen for generously providing plasmids, cell lines and experimental protocols. The authors thank Susan Shao, Dick van den Boomen, and Ke Liang for critical reading of the manuscript and constructive criticism. We acknowledge the Harvard Cryo-EM Center for Structural Biology and the Janelia CryoEM Facility.

## Author contribution

A.K.P. and T.A.R. conceptualized the project. A.K.P. performed experiments, T.A.R. supervised the experiments. A.K.P. and T.A.R. wrote the manuscript.

## List of Supplementary Information

Supplementary Figures 1-10

Supplementary Table 1

## Material and Methods

### Plasmids and cloning

DNA constructs were generated using standard cloning procedures. Sequences of interest were amplified by PCR from the indicated templates using Q5 High-Fidelity DNA Polymerase (NEB) and cloned into the indicated vectors by Gibson assembly (NEB). Derlin-1, Derlin-2, Derlin-3, TMEM129, and PGRMC2 were obtained by gene synthesis (IDT). Dfm1 and Der1 genes were PCR-amplified from the yeast plasmids pRS423-Dfm1 and pRS423-Der1, respectively. US11 was amplified from the lentiviral construct pHRSIN-US11-IRES-mCherry, a kind gift from Paul Lehner (University of Cambridge, UK).

For structure determination, Derlin1-TEV-SBP and TMEM129(1-246)-TEV-FLAG, separated by an internal ribosome entry site (IRES), were cloned into the high-expression vector pCAG. Similarly, Derlin1-TEV-SBP, Derlin2-TEV-SBP, Derlin3-TEV-SBP, Dfm1-TEV-SBP, Der1-TEV-SBP, full-length TMEM129-TEV-FLAG, and FLAG-US11 were cloned into pCAG. In all US11 constructs, the indicated tags were inserted after the annotated signal sequence (following residue 17). The TMEM129 RING domain (residues 247-362) was cloned into the pGEX vector, and the Derlin-1 C-terminus (residues 210-251) was fused to the C-terminus of 6xHis-MBP and cloned into the bacterial expression vector pET28b.

For flow cytometry and cell-based assays, the pHRSIN lentiviral backbone was used to generate pHRSIN-Derlin-1-mCherry, pHRSIN-TMEM129-mCherry and pHRSIN-mCherry-GGSGG-US11. For crosslinking experiments, cysteine mutants were introduced into HA-tagged Derlin-1 (pHRSIN-Derlin-1-HA) and FLAG-tagged US11 (pHRSIN-FLAG-US11). For the US11 transmembrane helix (TMH) exchange constructs, the US11 TMH (residues 183-203) was replaced with the annotated TMHs of human TCRα (residues 116-138), human CD3δ (residues 106-126), or human tapasin (residues 415-435) using overlapping primers.

To test degradation induced by the TMH of US11, the TMH (residues 183-204) and luminal extension (residues 145-204) were fused to BFP at the N-terminus and to the cytosolic tail of HLA-A2 at the C-terminus (RRKSSDRKGGSYSQAASSDSAQGSDVSLTACKV), enabling TMEM129-dependent degradation [REF]. To generate a non-degradable HC variant, all lysine residues in the cytosolic tail of GFP-HLA-A2 were mutated to arginine and all Serines, the Threonine and the Cysteine were mutated to Alanine (RR**<u>KSS</u>**DR**<u>K</u>**GG**<u>S</u>**Y**<u>S</u>**QAA**<u>SS</u>**D**<u>S</u>**AQG**<u>S</u>**DV**<u>S</u>**L**<u>T</u>**A**<u>CK</u>**V).

For CRISPR-Cas9 knockouts, the gRNAs targeting TMEM129 (GACCTTCACTCTCGCCTATC) and Derlin-1 (GTGGGTCGAAGATGTCGGAC) were cloned into lentiCRISPR v2 (Addgene #52961) to generate TMEM129 and Derlin1 knockout cell lines. Point mutations were introduced by standard site-directed mutagenesis. All constructs were verified by DNA sequencing.

### Cell lines and cell culture

HeLa GFP-HLA-A2, HeLa GFP-HLA-A2 US11, HeLa GFP-HLA-A2 US11 Derlin-1 knockout, and HeLa GFP-HLA-A2 US11 TMEM129 knockout cells were a gift from Paul Lehner’s group (REF). HeLa GFP-HLA-A2 Derlin-1 knockout and HeLa GFP-HLA-A2 TMEM129 knockout cells were generated by CRISPR-Cas9 gene editing. HeLa GFP-HLA-A2 cells were transiently transfected with lentiCRISPR v2 gDerlin-1 or lentiCRISPR v2 gTMEM129 using Lipofectamine 3000 (Thermo Fisher Scientific). Cells were selected with 2.5 µg/mL puromycin from 24 to 72 h post-transfection, followed by single-cell cloning. Clones were verified by sequencing and tested functionally by monitoring GFP-HLA-A2 levels upon US11 expression, followed by complementation of the knockout cells with wild-type Derlin-1 or TMEM129, respectively. The Derlin-1 knockout was additionally confirmed by immunoblotting with Derlin1 antibodies. Commercially available antibodies against TMEM129 did not detect a specific band in the parental HeLa GFP-HLA-A2 cell line.

To analyze the effect of mutations in Derlin-1 or TMEM129 on US11-mediated GFP-HC degradation, wild-type or mutant proteins were expressed in the respective knockout cell line by lentiviral transduction. Briefly, packaging (pMD.GagPol), envelope (pMD.VSVG), and transfer (pHRSIN) plasmids were co-transfected into 293T cells. Viral supernatants were harvested at 48 h, filtered, and applied to target cells in the presence of 1 µg/mL polybrene (MilliporeSigma). The cells were washed with PBS 24 h post-transduction to remove residual viral particles, selected with 150 µg/mL hygromycin B (Thermo Fisher Scientific), and analyzed by flow cytometry 5-7 days post-transduction.

HeLa and HEK293T cells were maintained in Dulbecco’s Modified Eagle Medium (DMEM, high glucose; Life Technologies) supplemented with 10% (v/v) fetal bovine serum (FBS; ATCC) and 100 U/mL penicillin-100 µg/mL streptomycin (Thermo Fisher Scientific). Cells were cultured at 37 °C in a humidified incubator with 5% CO₂ and passaged at 70-90% confluency using 0.05% trypsin-EDTA (Thermo Fisher Scientific). Stable cell lines were maintained under the appropriate selection. The cells were routinely tested for mycoplasma contamination.

### Protein expression and purification

All chemicals were obtained from MilliporeSigma unless otherwise indicated. Recombinant proteins were transiently expressed in FreeStyle 293-F cells grown in FreeStyle 293 Expression Medium (Thermo Fisher Scientific). Cells were cultured in suspension at 37 °C in a humidified incubator with 5% CO₂ and transfected at a density of 2 × 10⁶ cells/mL with pCAG-Derlin1-SBP-IRES-TMEM129(1-246)-FLAG using PEI MAX (Polysciences, 24765) at a DNA:PEI ratio of 1:3 (w/w). The cells were grown for 72 h after transfection and harvested by centrifugation. Cell pellets were resuspended in buffer A (50 mM HEPES pH 7.5, 150 mM NaCl, protease inhibitor cocktail [SelleckChem]) and lysed by sonication for 10 min (Branson Digital Sonifier, 10% intensity, 0.5 s pulses). Cell debris were removed by centrifugation, and membranes were pelleted by ultracentrifugation for 1 h at 41,000 rpm in a Ti45 rotor. The membranes were solubilized for 1 h at 4 °C in buffer A supplemented with 1% digitonin, and insoluble material was removed by ultracentrifugation. The supernatant was incubated for 1 h with High-Capacity Streptavidin Agarose resin (Thermo Fisher Scientific). The resin was washed with buffer A containing 0.1% digitonin, and bound protein was eluted with buffer A containing 0.1% digitonin, 2 mM biotin, and 10% glycerol. The eluate was incubated for 1 h with anti-FLAG M2 agarose beads (MilliporeSigma). The beads were washed, and bound protein was eluted with 5 column volumes (CV) of buffer A containing 0.1% digitonin, 10% glycerol, and 0.2 mg/mL 3×FLAG peptide. The complex was further purified by size-exclusion chromatography (SEC) on a Superdex 200 Increase 3.2/300 column equilibrated in 25 mM HEPES pH 7.4, 150 mM NaCl, and 0.05% digitonin. Peak fractions were pooled, analyzed by SDS-PAGE and Coomassie Brilliant Blue staining, and concentrated to ∼6 mg/mL for cryo-EM analysis.

Derlin proteins and variants were purified on a small scale as described above, with the following modifications. The eluate from the streptavidin resin was concentrated and injected onto a Superdex 200 Increase 3.2/300 column. Fractions eluting between 0.8 and 1.7 mL were analyzed by SDS-PAGE and immunoblotting with an antibody against the SBP tag. Peak fractions were pooled and analyzed by SDS-PAGE and Coomassie Brilliant Blue staining.

GST-TMEM129 RING and His-MBP-Derlin1Cterm were expressed in *E. coli* XL1-Blue cells. Cultures were grown in LB medium supplemented with the appropriate antibiotic at 37 °C to an OD₆₀₀ of 0.6, and expression was induced with 0.5 mM IPTG at 20 °C overnight. Cells were harvested by centrifugation and resuspended in buffer C (50 mM HEPES pH 7.5, 500 mM NaCl) supplemented with 1% Triton X-100 and protease inhibitor cocktail, and with 40 mM imidazole for His-tagged proteins. Cells were lysed by sonication (Branson Digital Sonifier, 70% intensity, 0.5 s pulses), and insoluble material was removed by centrifugation (20,000 rpm, 20 min, Ti45 rotor). Clarified lysates were incubated for 1 h at 4 °C with Ni-NTA resin (Thermo Fisher Scientific) or Glutathione Agarose 4B (Prometheus, 20-543) equilibrated in buffer C. After washing with buffer C, proteins were eluted in 50 mM HEPES pH 7.5, 150 mM NaCl supplemented with either 400 mM imidazole (His-MBP-Cterm) or 4 mM reduced glutathione (GST-RING). His-MBP-Cterm was dialyzed overnight against 50 mM HEPES pH 7.5, 150 mM NaCl. GST-RING was further purified by SEC on a Superdex 75 10/300 GL column equilibrated in 50 mM HEPES pH 7.5, 150 mM NaCl. Fractions were analyzed by SDS-PAGE and relevant fractions were pooled. Purified proteins were concentrated and their concentration determined by absorbance at 280 nm. Proteins were stored at -80 °C until use. MBP, MBP-Cterm, and MBP-3A-Cterm were labeled with NHS-DyLight 800 (Thermo Fisher Scientific) according to the manufacturer’s instructions. A 5-fold molar excess of dye was added slowly to the protein, and the reaction was incubated for 2 h at room temperature. Excess dye was removed using a PD-10 desalting column.

### Cryo-EM sample preparation

Purified Derlin1-ΔRINGTMEM129 complex was concentrated to 5.6 mg/mL for cryo-EM analysis. The sample was applied to glow-discharged Quantifoil R1.2/1.3 Cu 400-mesh grids. The grids were blotted for 6 s with blotting force 6 at 4 °C and 100% relative humidity and plunge-frozen in liquid ethane using a Vitrobot Mark IV (Thermo Fisher Scientific).

Cryo-EM data were collected on a Titan Krios G4 transmission electron microscope at Janelia Research Campusoperated at 300 kV and equipped with a Gatan K3 direct electron detector and a GIF Quantum energy filter with a 20 eV slit width. Movies were recorded in super-resolution mode using SerialEM at a nominal magnification of 81,000×, corresponding to a calibrated pixel size of 0.857 Å/pixel at the physical pixel level; 0.4285 Å/pixel in super-resolution. Each movie was acquired with a total electron dose of approximately 55 e⁻/Å² fractionated over 50 frames, with a defocus range of -1.0 to -2.5 µm. Data collection parameters are summarized in Table S1.

### Cryo-EM data processing

Cryo-EM movies were processed in cryoSPARC v4.7.1. Beam-induced motion correction and dose weighting were performed with Patch Motion Correction, and contrast transfer function (CTF) parameters were estimated with Patch CTF Estimation. Micrographs with excessive motion, poor CTF fits, or other quality defects were excluded. Particles were initially picked using blob picking, and the resulting 2D class averages were used to generate templates for template-based picking, yielding 1,885,771 particles. These particles were subjected to multiple rounds of 2D classification, and classes with well-defined structural features (277,776 particles) were retained. Selected particles were used for ab initio reconstruction with two classes. The class containing protein features (89,769 particles) was further refined by heterogeneous refinement, followed by non-uniform refinement with either C1 or C3 symmetry imposed. For the C3 map, local 3D refinement was performed using a soft mask around Derlin1-TMEM129.

To resolve the conformational state of individual Derlin-1 protomers, C3 symmetry expansion was applied to the particles from the C1 non-uniform refinement. Focused 3D classification was then performed using a soft mask around a single Derlin-1 protomer. Three classes showing well-defined density for the gating loop were selected and subjected to local 3D refinement. Local resolution estimation and map sharpening were performed in cryoSPARC. Resolution was estimated using the gold-standard Fourier shell correlation (FSC) criterion at a threshold of 0.143.

### Model Building

An atomic model of the TMEM129-Derlin1 trimer was built into the cryo-EM map refined with C3 symmetry. AlphaFold2 predictions of TMEM129 and Derlin1 were used as initial models. Three copies of each predicted structure were docked into the density by rigid-body fitting and then manually modified in Coot to optimize the fit to the experimental density. For the maps obtained by focused refinement of individual Derlin1 protomers, the corresponding protomer from the trimer model was docked into the density and manually refined in Coot. Side-chain conformations were adjusted locally to improve their fit to the density. The models were further refined by real-space refinement in PHENIX and validated using MolProbity^68^. Refinement and validation statistics are provided in Table S1.

### Native pull-down experiments

To analyze TMEM129 mutants, cells stably expressing TMEM129-mCherry variants were harvested 5-7 days after lentiviral transduction and antibiotic selection. To analyze Derlin1 mutants at the interface with TMEM129, Derlin1-SBP or Derlin2-SBP constructs were transiently co-expressed with TMEM129-FLAG constructs in HeLa cells as indicated, using Lipofectamine 3000 (Thermo Fisher Scientific) for transfection according to the manufacturer’s instructions. To analyze binding of Derlin1 to US11, constructs coding for FLAG-US11 and Derlin1-SBP were either transiently co-transfected into HeLa cells, or FLAG-US11 was transiently expressed in cells stably expressing Derlin-1-mCherry, as described above. To analyze binding of US11 mutants to Derlin1, cells stably expressing mCherry-US11 variants were harvested after lentiviral transduction and antibiotic selection.

Transfected cells were harvested 60-72 h after transfection, and transduced cells were harvested after antibiotic selection. Cells were lysed for 1 h on ice in buffer A (25 mM HEPES pH 7.4, 150 mM NaCl) supplemented with 1% digitonin and protease inhibitor cocktail. Insoluble material was removed by centrifugation at 21,000 × g for 20 min at 4 °C. The cleared lysates were incubated for 1 h at 4 °C with High-Capacity Streptavidin Agarose resin (Thermo Fisher Scientific), anti-FLAG M2 agarose beads (MilliporeSigma), or RFP-Trap Magnetic Agarose (Proteintech) for SBP-, FLAG-, or mCherry-tagged proteins, respectively. Beads were washed three times with buffer A containing 0.1% digitonin, and bound proteins were eluted in 2× SDS sample buffer at 65 °C for 10 min.

### SDS-PAGE and immunoblotting

Unless otherwise specified, samples analyzed by SDS-PAGE were heated for 10 min at 65 °C in SDS loading buffer (Bio-Rad, 1610747) containing 50 mM dithiothreitol (DTT; GoldBio) and resolved by SDS-PAGE on 4-20% Criterion TGX precast polyacrylamide gels.

For immunoblotting, proteins were transferred onto nitrocellulose membranes. Membranes were blocked and incubated with the primary antibodies in TBST supplemented with 5% (w/v) non-fat milk, followed by HRP-conjugated secondary antibodies (Thermo Fisher Scientific) or fluorescently labeled secondary antibodies (IRDye 800CW or IRDye 680CW; LI-COR Biosciences). Fluorescent blots were imaged on an Odyssey M imaging system (LI-COR Biosciences). For chemiluminescent detection, membranes were incubated with SuperSignal West Dura Extended Duration Substrate (Thermo Fisher Scientific) and imaged on an ImageQuant 800 system (Cytiva).

Proteins were detected with the following antibodies: anti-SBP (clone 20, MilliporeSigma), anti-mCherry (26765-1, Thermo Fisher Scientific), anti-Derlin-1 (HPA016562, MilliporeSigma), anti-FLAG (F7425, MilliporeSigma), anti-Hrd1 (MBS9212277, MyBiosource), or anti-tubulin (sc-53029, Santa Cruz Biotechnology).

### Maleimide PEG-3000 labeling experiment

Membranes were prepared from Derlin-1 knockout HeLa cells stably expressing HA-tagged Derlin-1 variants carrying cysteines at different positions. The cells were harvested by trypsinization, resuspended in buffer M (10 mM HEPES, 50 mM NaCl, 250 mM sorbitol, 1 mM EDTA) supplemented with protease inhibitor cocktail (SelleckChem), and lysed by passing them 10 times through a 21-gauge needle. Cell debris and nuclei were removed by centrifugation at 1,500 × g for 3 min, and membranes were pelleted from the supernatant by centrifugation at 21,000 × g for 30 min and resuspended in buffer M.

The membrane suspension was divided into three equal aliquots: untreated, treated with PEG-maleimide, and treated with PEG-maleimide in the presence of detergent. PEG-Mal ( MilliporeSigma) was added to a final concentration of 2 mM and samples were incubated for 90 min at 4 °C with gentle agitation. Where indicated, membranes were solubilized with 1% (w/v) digitonin. Unreacted PEG-Mal was quenched with 40 mM N-ethylmaleimide (NEM) for 5 min, and samples were prepared for SDS-PAGE and immunoblotting as described above using anti-HA antibodies (clone 3F10, Roche).

Band intensities were quantified using the Gel Analyzer tool in ImageJ. After background subtraction, the intensity of the PEG-labeled band in the detergent-solubilized sample was set to 100%, and labeling in the other samples was expressed relative to it.

### Disulfide-mediated crosslinking

Derlin1 knockout HeLa cells stably expressing HA-tagged Derlin1 variants with engineered cysteines were transiently transfected with FLAG-US11 variants carrying cysteines in the transmembrane helix. To monitor Derlin-1 trimer formation, HeLa cells were transiently transfected with Derlin-1-SBP variants carrying cysteines at the trimer interface. Cells were harvested 60-72 h after transfection, and membranes were isolated as described above.

Membrane suspensions were incubated with the oxidizing agent diamide (400 µM; MilliporeSigma) for 1 h at 37 °C with gentle agitation. Unreacted diamide was quenched with 40 mM N-ethylmaleimide (NEM) for 5 min at 37 °C. Membranes were then solubilized with 1% (w/v) digitonin for 1 h at 4 °C with shaking and clarified by centrifugation at 21,000 × g for 10 min at 4 °C. FLAG-US11 was immunoprecipitated from the supernatant using anti-FLAG M2 agarose beads (MilliporeSigma) and the bound material was eluted by heating in 2× SDS loading buffer without DTT. Where indicated, 50 mM DTT was added to the eluate to reduce disulfide bonds.

To test whether US11 promotes Derlin-1 trimerization, Derlin1-SBP variants carrying engineered cysteines were transiently transfected at a low level (1:20 of the standard amount of DNA) into HeLa cells. Where indicated, the cells were co-transfected with increasing amounts of FLAG-US11 and a non-degradable GFP-HLA-A2 variant, which stabilizes US11 in cells [REF]. At 24 h after transfection, cells were incubated with 400 µM diamide in the culture medium for 1 h. Unreacted diamide was quenched with 40 mM NEM in PBS for 10 min. The cells were lysed for 1 h on ice in 25 mM HEPES pH 7.4, 150 mM NaCl, 1% Triton X-100, and protease inhibitor cocktail. The lysates were clarified by centrifugation, mixed with 6× SDS sample buffer with or without DTT, and analyzed by SDS-PAGE and immunoblotting, as described above, using anti-HA (clone 3F10, Roche) and anti-FLAG (F7425, MilliporeSigma) antibodies.

### Flow cytometry

Cells were harvested by trypsinization, washed once with PBS, resuspended in PBS, and analyzed on an Attune NxT flow cytometer (Thermo Fisher Scientific). The data were analyzed using FlowJo v11 (BD Biosciences). The cells were identified by forward and side scatter, and doublets were excluded by FSC-A vs. FSC-H gating. Fluorescence gates were set using non-expressing control cells. Cells expressing tags variants of Derlin1, TMEM129, or US11 were identified by gating on mCherry-positive cells. For the GFP-HLA-A2 degradation assays, GFP fluorescence was quantified only within the mCherry-positive population.

### In vitro bead-binding assay

Glutathione Agarose 4B beads (Prometheus, 20-543) were incubated with 50 µM purified GST-tagged TMEM129 RING domain and a 5-fold molar excess of DyLight 800-labeled MBP, MBP-Cterm, or MBP-3A-Cterm in assay buffer (25 mM HEPES pH 7.4, 150 mM NaCl, 1 mg/mL BSA) for 30 min at 25 °C with agitation. The beads were diluted in 10 volumes of assay buffer and transferred to a 96-well glass-bottom plate. Images were acquired on a Nikon Ti inverted microscope equipped with a Yokogawa CSU-X1 spinning-disk confocal unit and a 20× objective, controlled by NIS-Elements software (Nikon). Images were analyzed in ImageJ.

### Proteoliposome reconstitution

Large unilamellar vesicles (LUVs) with the lipid composition POPC:POPE:POPS:liver PI (55:25:10:10 molar ratio; Avanti Polar Lipids) were prepared at 10 mg/mL in buffer B (25 mM HEPES pH 7.4, 150 mM NaCl) by rehydration of the lipid mixture in buffer B, repeated freeze-thawing and extrusion through a 200 nm polycarbonate filter.

LUVs were partially destabilized by titration with n-dodecyl-β-D-maltoside (DDM; ∼0.1% w/v) and incubated for 5 min at room temperature (RT). Purified proteins were then added at a lipid-to-protein ratio of 200:1 and incubated for 30 min. The detergent was removed by adding activated Bio-Beads SM-2 (Bio-Rad) in three portions with rotation at 4 °C. The final incubation was carried out overnight. The Bio-Beads were removed, and the sample was centrifuged for 5 min at 21,000 × g to remove aggregates. The supernatant was loaded onto the bottom of a step gradient of 70%, 20%, and 0% (w/v) Nycodenz in buffer B. The samples were centrifuged for 1 h at 240,000 × g in a TLS-55 rotor. Proteoliposomes float to the top of the gradient, whereas non-reconstituted protein pellets to the bottom. The top fraction was collected and analyzed by SDS-PAGE and Coomassie staining, as described above.

The protein concentration in the proteoliposomes was determined by the absorbance at 280 nm and liposomes with equal protein concentrations were used for the following assay. The samples were diluted 10-fold in buffer B and stained with merocyanine 540 (MC540) for 15 min at RT in the dark. The fluorescence of MC540 increases when it inserts into membranes with loosely packed lipids. Fluorescence emission at 580 nm and emission spectra (550-700 nm) were recorded in triplicate on a BioTek Synergy Neo2 plate reader with 540 nm excitation wavelength. At the end of the experiment, DDM was added to a final concentration of 0.1% (w/v) to solubilize the membranes, and the fluorescence was measured again to confirm equivalent lipid concentrations across samples.

### Molecular dynamics simulations

All-atom molecular dynamics (MD) simulations were performed with GROMACS ^69^ using the CHARMM36 force field ^70^. Initial structural models were taken from the cryo-EM structure of the TMEM129-Derlin1 complex or from an AlphaFold3 ^71^ prediction of the US11 TMH, and the systems were prepared with CHARMM-GUI ^72,73^. US11 TMH was placed in a distance of 20 A from the Derlin1-lateral gate. Each complex was embedded in a hydrated lipid bilayer approximating the ER lipid composition (POPC:POPI:POPE, 6:1:3 molar ratio; 312 or 336 lipids in total, depending on the system), solvated with TIP3P water ^74^, and supplemented with 150 mM NaCl.

The systems were energy-minimized and equilibrated under positional restraints, followed by production runs in the isothermal–isobaric (NPT) ensemble at constant particle number N, pressure P, and temperature. Temperature was maintained at 310 K using the Nosé-Hoover thermostat ^75,76^, and pressure was held at 1 bar using semi-isotropic Parrinello-Rahman coupling ^77^. Long-range electrostatics were treated with the particle-mesh Ewald (PME) method ^78^. Bonds involving hydrogen atoms were constrained with the LINCS algorithm^79^, allowing a 2 fs integration time step.

Membrane properties, including area per lipid (0.63 nm²), bilayer thickness (3.8 nm), and acyl-chain order parameters, were computed over the production trajectories and confirmed that the bilayer remained in a well-equilibrated fluid (liquid-crystalline) phase. Trajectories were analyzed with VMD ^80^. Root-mean-square deviation (RMSD)and inter-residue distances were calculated as appropriate.

### Sequence alignment, structure prediction, and evolutionary analysis of Derlin family proteins

Protein sequences were retrieved from UniProt using the indicated accession numbers. Multiple sequence alignments were generated with MUSCLE using default parameters, visualized and manually inspected in Jalview, and used to identify conserved residues and sequence motifs.

Structures of the TMEM129-Derlin-1 complex, the TMEM129 RING domain, and the Derlin-1 C-terminal region were predicted with AlphaFold 3 using the AlphaFold Server.

Homologs of the Derlin family were identified by iterative PSI-BLAST searches (nr database, 10 iterations, default parameters) using human Derlin1, human Derlin2, S. cerevisiae Dfm1, and S. cerevisiae Der1 as queries. Homologous sequences from selected eukaryotic species, chosen to represent the major evolutionary clades and classical model organisms, were retrieved from UniProt and aligned with MUSCLE. Among archaea, *Promethearchaeum syntrophicum* and *Lokiarchaeum ossiferum* were included because their genomes are completely annotated. Trimeric assemblies of the conserved rhomboid 6TMH domain of selected Derlin homologs were predicted with AlphaFold 3 ^81^. A maximum-likelihood phylogenetic tree was calculated in Jalview, and the tree, alignment, and structure predictions were visualized together in iTOL. The species analyzed, accession numbers, and structure predictions are listed in Supplementary Fig. 10A.

Paired TMH2 sequences from Derlin family proteins, designated “trimer” and “monomer” from 20 species were compared using a custom Python script (pandas, NumPy, SciPy, Matplotlib). Sequences were validated against the 20 standard amino acids, and a feature vector was calculated for each helix. Global features included helix length; the frequency of each amino acid; mean hydrophobicity (Kyte-Doolittle scale); the fraction of aromatic (F, W, Y, Y+W), polar (S, T, N, Q, C, Y), charged, positive (K, R, H), or negative (D, E) amino acids; net charge per residue; and the magnitude and orientation of the hydrophobic moment (calculated for an α-helix with 100° rotation per residue). Each helix was additionally divided into approximately equal N-terminal, middle, and C-terminal segments, for which amino-acid frequencies, mean hydrophobicity, and the fraction of aromatic and polar amino acids were determined. Positional features included the normalized mean position and spread of aromatic and polar residues.

For each pair, similarity was quantified by the Pearson correlation between the trimer and monomer feature vectors across all features. Feature differences (trimer minus monomer) were computed for every pair and summarized across pairs. Selected features (mean hydrophobicity and Y+W fraction) are shown as group means ± standard error of the mean (SEM).

### Statistical analysis

Statistical analyses were performed using GraphPad Prism and Python. Data are presented as mean ± standard deviation (SD) or standard error of the mean (SEM) as indicated in the figure legends. At least three independent biological replicates (*N*) were performed for functional assays.

## Supplementary Material

**Figure S1.**
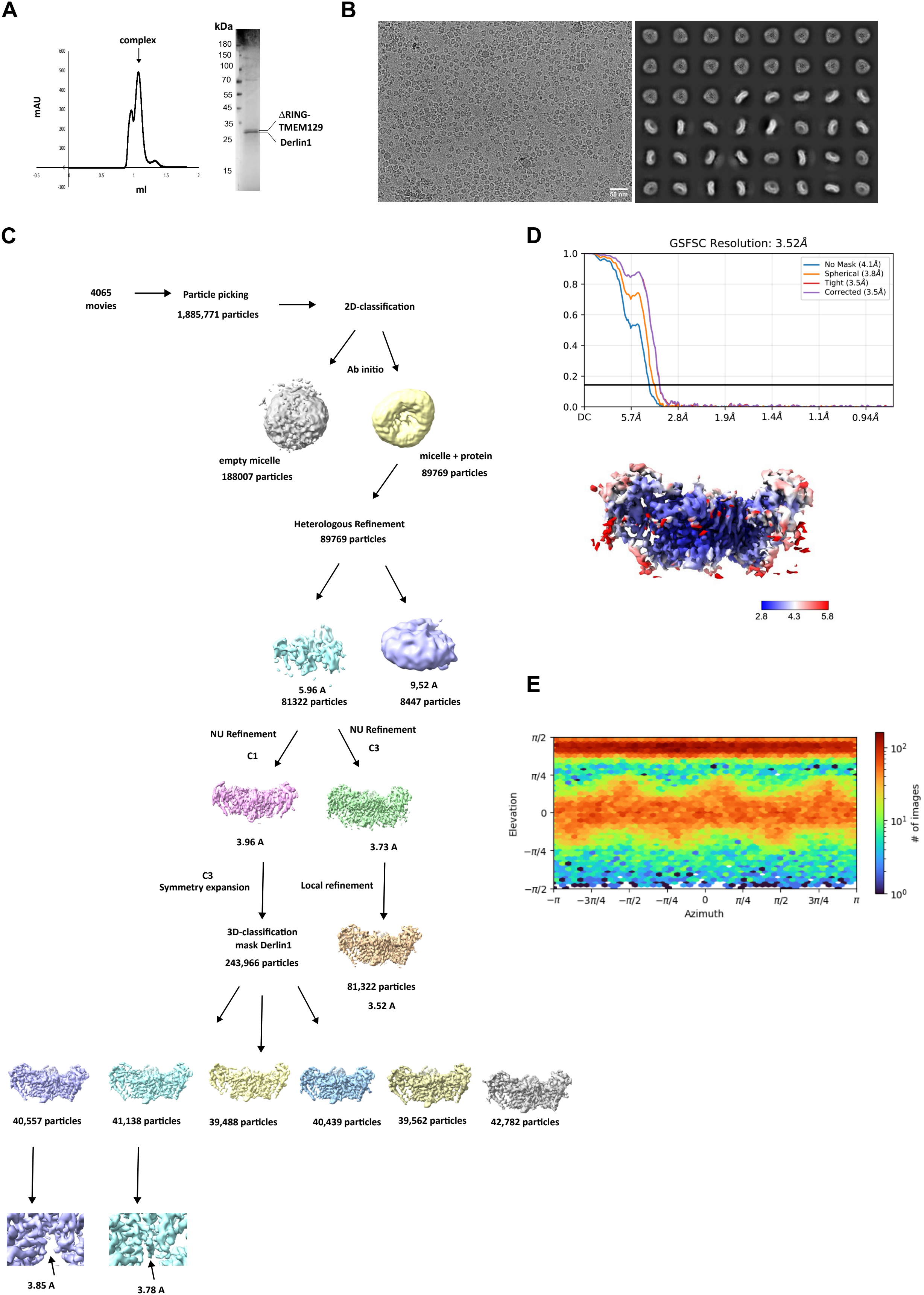
Purification of the Derlin1-TMEM129 complex and its analysis by cryo-EM. (A) Derlin1-TMEM129 complex purified by affinity chromatography was subjected to size exclusion chromatography. The peak fraction was analyzed by SDS-PAGE and Coomassie blue staining. (B) Representative raw cryo-EM micrograph and 2D average classes (scale bar 50 nm). (C) Data-processing scheme. (D) Fourier shell correlation (FSC) plots and local resolution (scale on the bottom). (E) Particle orientation distribution.

**Figure S2.**
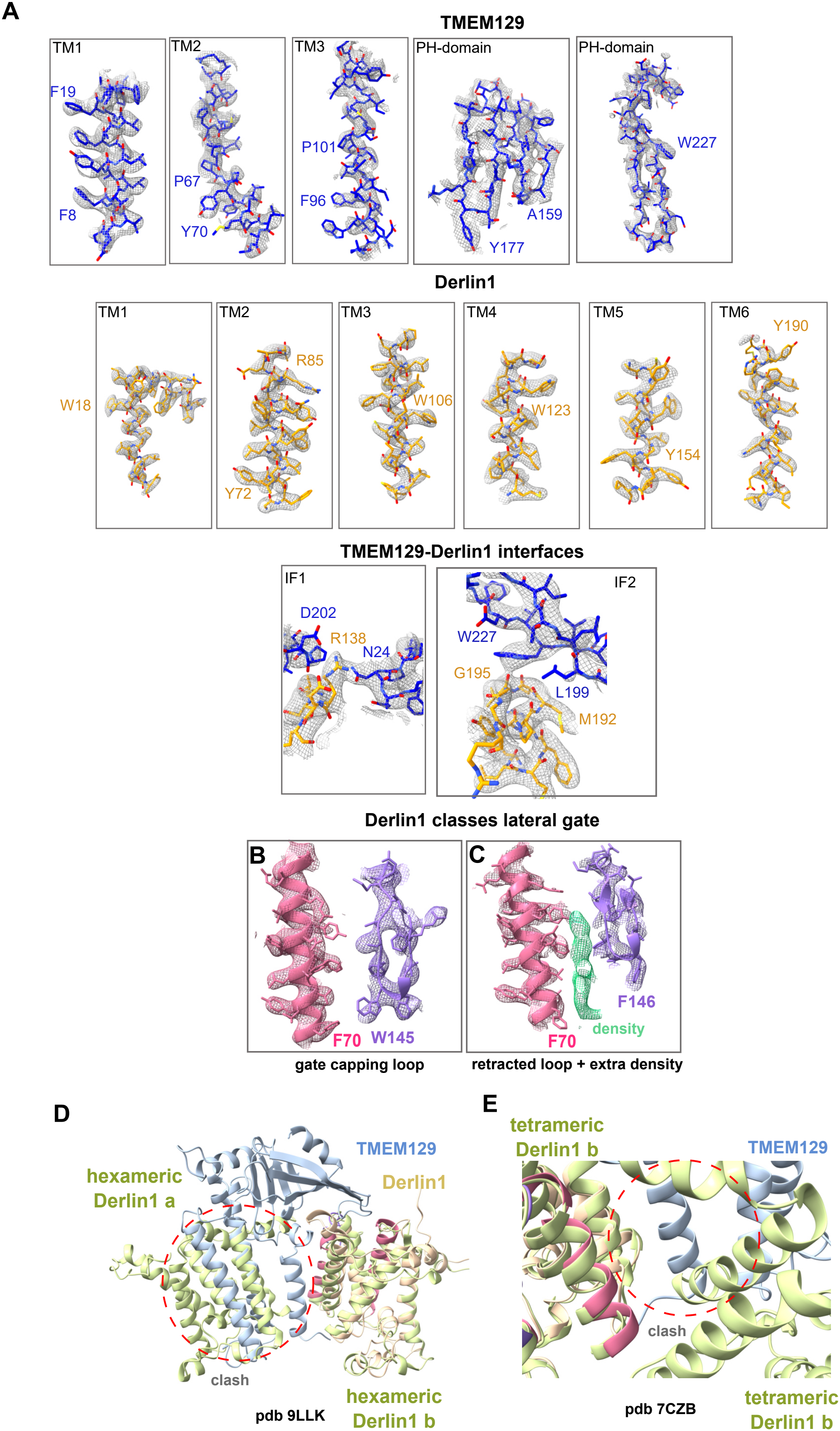
Fit of the model into the density map. (A) Density maps for different segments of TMEM129, Derlin1, and the interfaces between TMEM129 and Derlin1, together with the models built into them. (B) Density map showing TMH2 of the lateral gate and the gating loop of Derlin1 in a particle class in which the loop sits in front of the gate. (C) As in (B), but for a particle class, in which the gating loop has retracted from the lateral gate. Some extra density (green) was seen in the lateral gate. (D) Overlay of TMEM129-Derlin1 (this study) with the hexameric Derlin1 complex (PDB code 9llK). Clashes between TMEM129 and Derlin1 in the hexamer are highlighted. (E) Overlay of TMEM129-Derlin1 (this study) with tetrameric Derlin1 complex (PDB code 7CZB). Clashes between TMEM129 and Derlin1 in the tetramer are highlighted.

**Figure S3.**
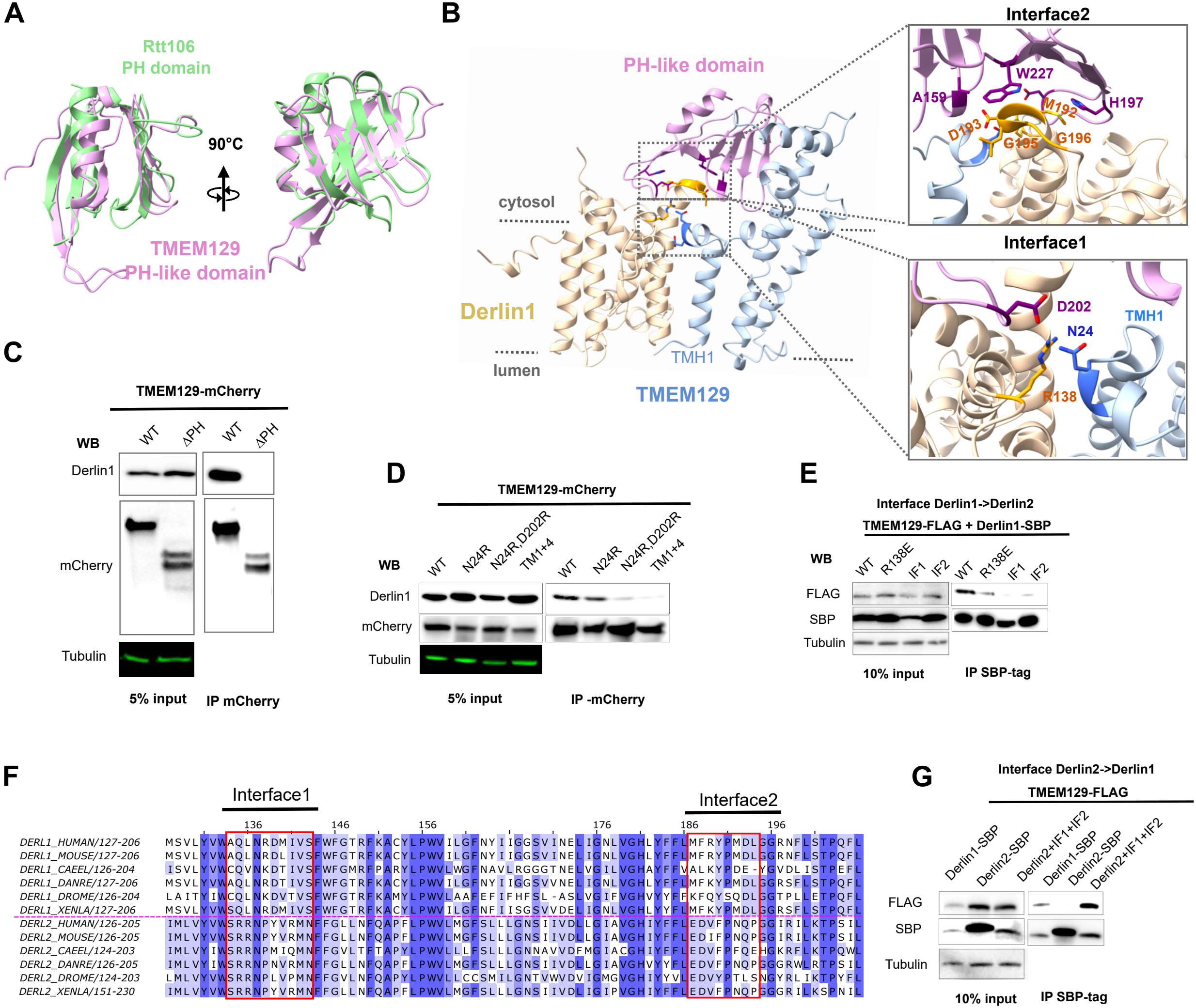
TMEM129 has a PH-like domain that mediates the interaction with Derlin1. (A) Overlay of cartoon models of the PH-domains of Rtt106 (green) and TMEM129 (pink) in two views. (B) Side view of a cartoon model of the Derlin1-TMEM129 complex showing interfaces 1 and 2 between the two proteins. The regions in the dotted boxes are shown in magnified views on the right. Residues involved in the interaction are labeled. (C) Wild-type cells were transfected with TMEM129-mCherry containing or lacking its PH-like domain. The samples were subjected to immunoprecipitation with mCherry antibodies, followed by SDS-PAGE and immunoblotting with mCherry or Derlin1 antibodies. Blotting for tubulin served as a loading control. (D) As in (C), but with TMEM129 variants that carry mutations in interface 1. TM1+4L indicates that TM1 was extended by four leucines. (E) Wild-type cells were transfected with TMEM129-FLAG and either wild-type Derlin1-SBP or the indicated Derlin1 mutants. Mutation R138E is at interface 1. In the IF1 and IF2 mutants, the interfaces 1 or 2 of Derlin1 were replaced by those of Derlin2. The samples were subjected to immunoprecipitation with SBP antibodies and analyzed by SDS-PAGE and immunoblotting for FLAG and SBP. Blotting for tubulin served as a loading control. (F) Sequence alignment of Derlin1 and Derlin2 from different organisms. Residues at the interfaces with TMEM129 are highlighted. (G) As in (E), but with either wild-type Derlin1 or Derlin2, or a mutant of Derlin2 in which both IF1 and IF2 are replaced by those of Derlin1.

**Figure S4.**
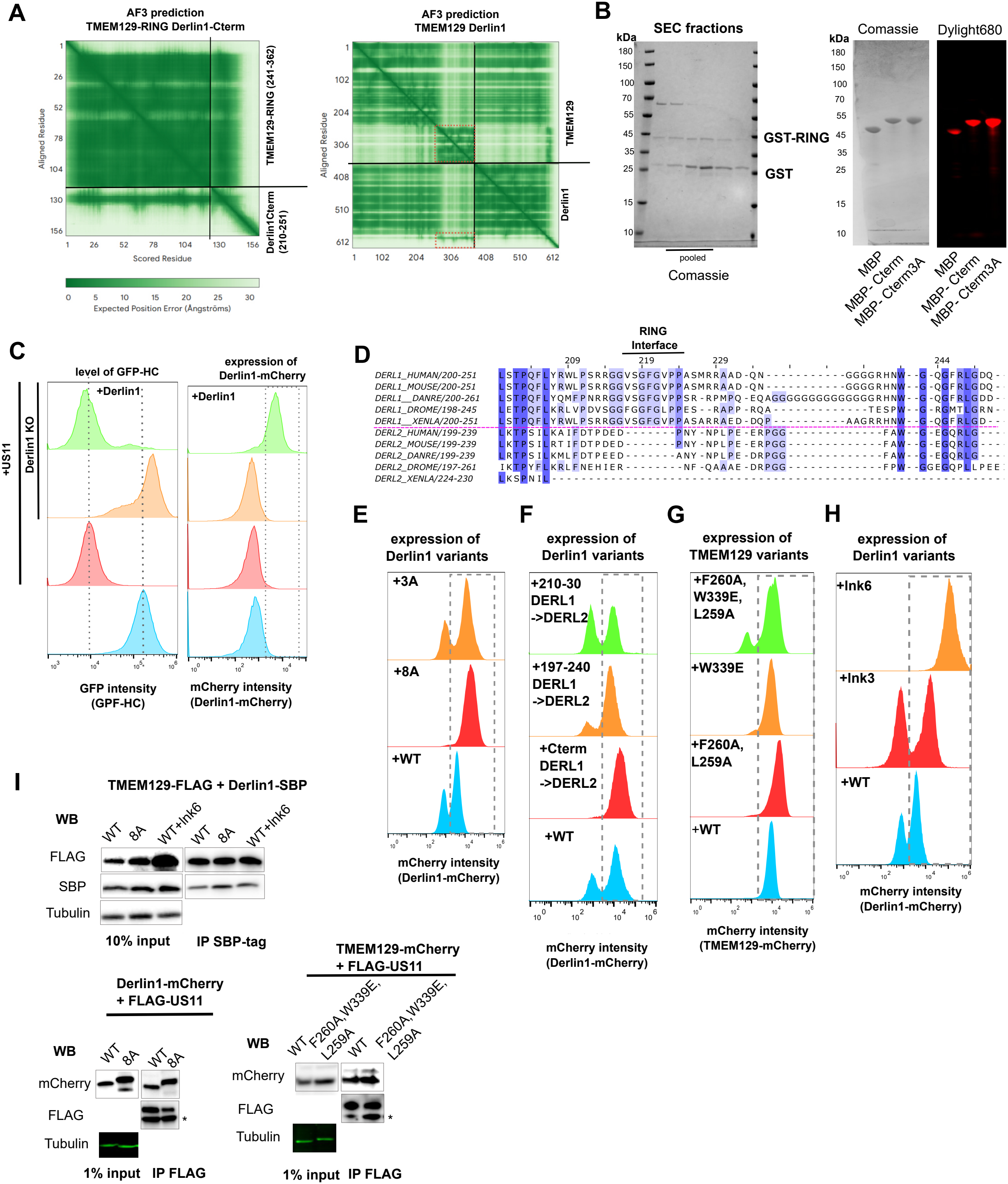
The C-terminal tail of Derlin1 interacts with the RING finger of TMEM129. (A) The left panel shows a PAE plot (scale on the bottom) for the AlphaFold3-predicted interaction between the C-terminus of Derlin1 (C-term) and the TMEM129 RING domain (ipTM 0.75). The right panel shows a similar plot, but for full-length Derlin1 (ipTM 0.65). The RING domain is highlighted by a red dotted box. (B) A GST-fusion of the RING finger of TMEM129 was expressed in E. coli and subjected to affinity purification followed by SEC. Fractions were subjected to SDS-PAGE and Coomassie blue staining (left panel). The middle panel shows a Coomassie-stained gel of purified MBP alone or after fusion to wild-type Derlin1 Cterm (MBP-Cterm) or to a mutant carrying mutations at the interface (MBP-Cterm3A). These proteins were labeled with the fluorescent dye Dylight680 (right panel). (C) Derlin-mCherry was expressed together with GFP-HC in wild-type cells or Derlin1 knockout cells. Where indicated, US11 was also expressed. The cells were subjected to flow-cytometry. (D) Sequence alignment of the C-termini of Derlin1 and Derlin2 from selected organisms. The region interacting with the RING finger of TMEM129 is highlighted. (E) Flow-cytometry analysis of Derlin1-mCherry levels in Derlin1 knockout cells expressing US11 and mCherry-taged Derlin1 variants in its Cterm. Mutant 8A: residues 219-226 mutated to alanine. The box highlights the gated population used for analysis of GFP-HC levels (shown in Fig. 2E). (F) As in (E), but for Derlin1 (DERL1) mutants in which the indicated segments were replaced by the corresponding regions of Derlin2. The GFP-HC levels are shown in Fig. 2F. (G) As in (E), but expressing TMEM129 variants in US11- and GFP-HC-expressing cells lacking TMEM129. The GFP-HC levels are shown in Fig. 2G. (H) As in (E), but with Derlin1 variants in which the distance between the membrane-embedded domain and Cterm was extended by 3 or 6 amino acids (lnk3 or lnk6). The GFP-HC levels are shown in Fig. 2H. (I) Left panel: Wild-type cells were transfected with TMEM129-FLAG and either wild-type Derlin1-SBP or the indicated Derlin1 mutants. Mutant 8A carries eight alanine mutations at the interface to the RING finger of TMEM129. Lnk6 has an extension of six amino acids following the membrane-embedded region. The samples were subjected to immunoprecipitation with SBP antibodies and analyzed by SDS-PAGE and immunoblotting for FLAG and SBP. Blotting for tubulin served as a loading control. Middle panel: Wild-type Derlin1-mCherry or the 8A mutant were co-expressed with FLAG-US11 in wild-type cells. The samples were subjected to immunoprecipitation with FLAG antibodies and analyzed by SDS-PAGE and immunoblotting for FLAG and mCherry. The star denotes a non-specific band. Right panel: As in the middle panel, but with TMEM129 carrying RING finger mutations at the interface with Derlin1-Cterm.

**Figure S5.**
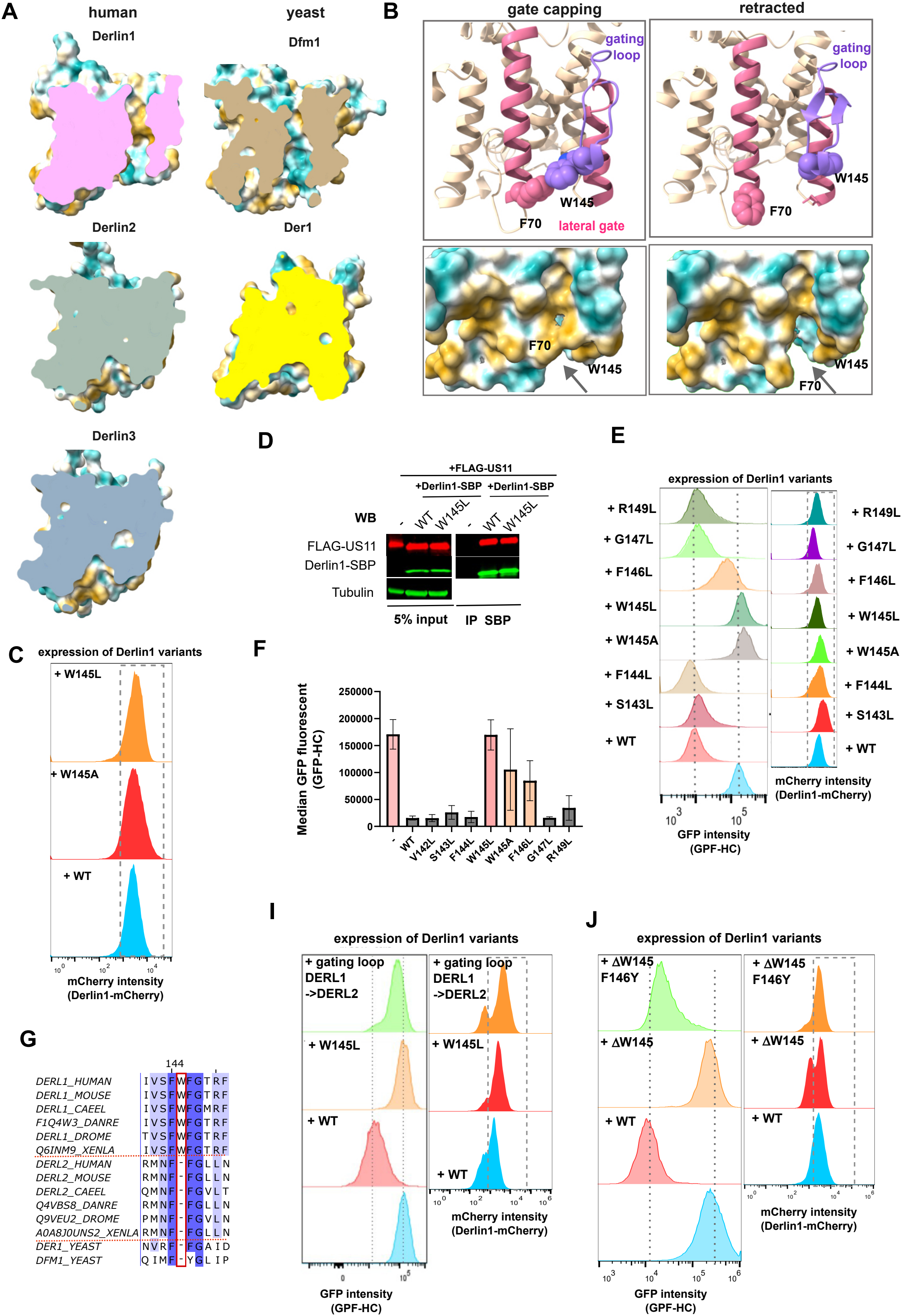
Function of Derlin1’s gating loop. (A) Cut-away views of space-filling models of different rhomboid-like proteins. The structures were either experimentally determined (Derlin1, this study; Der1, PDB code 6vjz) or predicted by Alphafold3 (Derlin2, Derlin3 and Dfm1). (B) Movement of Derlin1’s gating loop, as seen in two different cryo-EM particle classes. The states correspond to the gate-capping and retracted states. The upper panels show cartoon models with the gate helices in red and the sealing residues F70 and W145 in calotte presentation. The lower panels show space-filling models with hydrophobic residues in yellow, and hydrophilic ones in blue. The arrow points to a cleft generated in the loop-retracted state. (C) Flow-cytometry analysis of Derlin1-mCherry levels in Derlin1 knockout cells expressing US11 and mCherry-tagged Derlin1 variants in the gating loop. The box highlights the gated population used for analysis of GFP-HC levels (shown in Fig. 3C). (D) Interaction of US11 with Derlin1 carrying the mutation W145L in the gating loop. FLAG-US11 and Derlin1-SBP were transiently co-expressed. After immunoprecipitation with SBP-antibodies, the samples were analyzed by SDS-PAGE and immunoblotting for FLAG and SBP. Blotting for tubulin served as a loading control. The right panel shows the position of the mutated residues in a cartoon model of Derlin1. (E) Upper panel: Effect of mutations in the gating loop of Derlin1 on the cellular levels of GFP-HC (left) and Derlin1-mCherry (right). Cells expressing the indicated variants of mCherry-tagged Derlin1 together with US11 were subjected to flow-cytometry. For each experiment, 30,000 cells were analyzed (N>3; error bars show standard deviation). The box highlights the gated population used for analysis of GFP-HC levels. (F) Quantification of the experiment in (E). The panel shows the median of GFP fluorescence, determined from three independent experiments. (G) Sequence alignment of the gating loops of different rhomboid-like proteins from selected organisms. (I) mCherry-tagged Derlin1 variants carrying mutations in the gating loop were expressed together with GFP-HC and US11 in Derlin-1 knockout cells. In one mutant (left panel), the gating loop of Derlin1 was replaced with that of Derlin2. The cells were analyzed by flow-cytometry for GFP-HC and Derlin1-mCherry levels. (J) As in (I), but Trp145 in the gating loop was deleted, generating a loop resembling that of Derlin2. In another mutant, the neighboring residue F146 was mutated to Tyr to mimic the gating loop sequence of Dfm1 The cells were analyzed by flow-cytometry for GFP-HC and Derlin1-mCherry levels.

**Figure S6.**
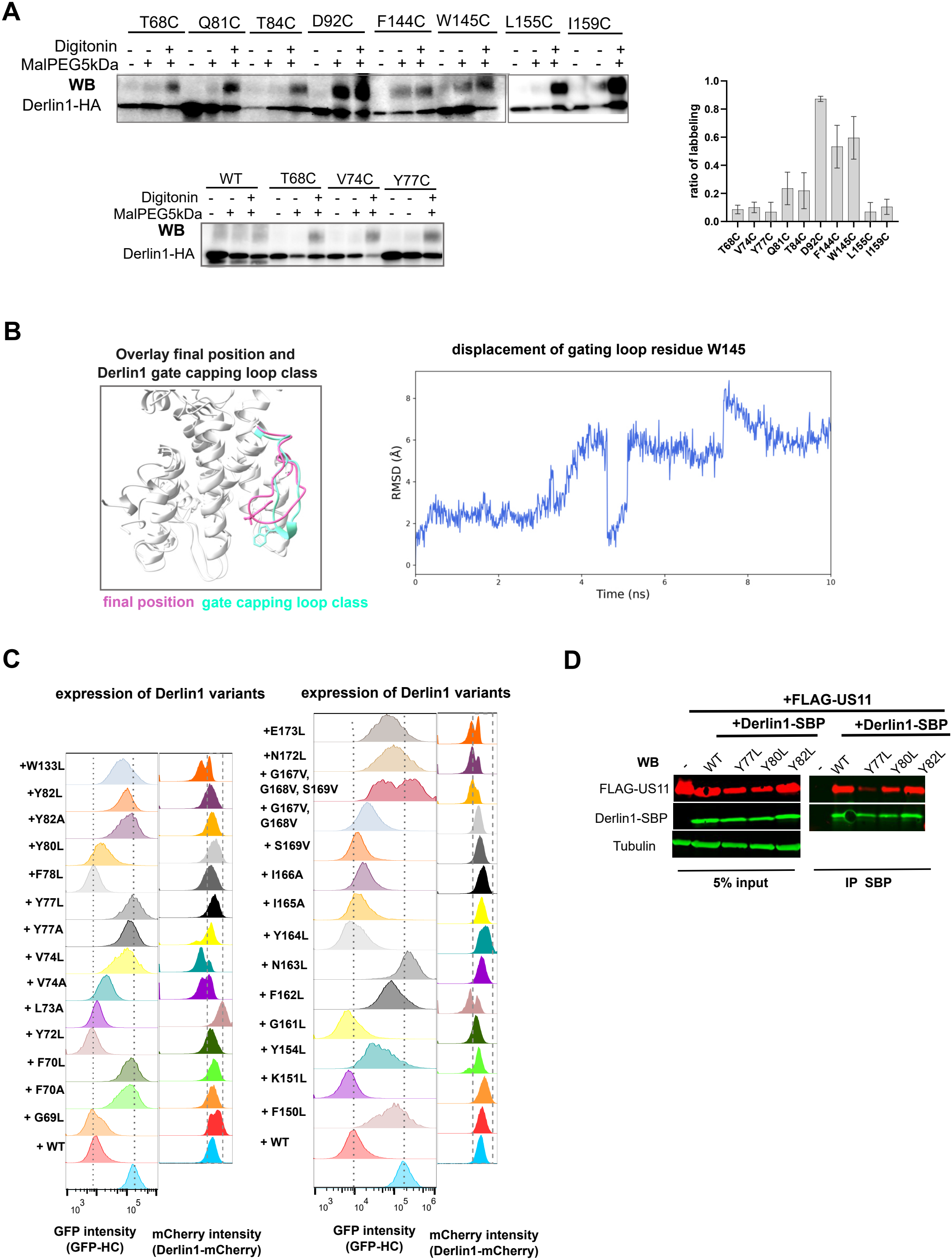
Movement of Derlin1’s gating loop. (A) Cysteines were introduced into the gating helices TMH2 (residues V74,Y 77, T84), TMH5 (residues L155, I159), or the gating loop (residues F144, W145) of HA-tagged Derlin1 (Derlin1-HA). Membranes containing these mutants were incubated with 5kDa maleimide-PEG, and the samples were subjected to SDS-PAGE and immunoblotting with HA antibodies. The lower right panel shows quantification of the data, with the extent of modification in detergent set to 100% (N=3; mean and standard deviation). (B) Molecular dynamics simulation of the movement of the gating loop. The simulation was started with the retracted conformation of the loop. The upper panel shows the trajectory of the movement of the gating loop residue W145. The lower panel shows the final position of the loop (pink) overlayed with the structure in which the loop caps the gate. (C) mCherry-tagged Derlin1 variants with the indicated mutations in TMH2, TMH5, or the luminal cavity were expressed together with GFP-HC and US11 in Derlin1 knockout cells. The cells were analyzed by flow-cytometry for expression of GFP-HC and Derlin1-mCherry. Quantification of the results is shown in Fig. 3G. (D) Interaction of US11 with Derlin1 carrying mutations in the lateral gate. FLAG-US11 and Derlin1-SBP were transiently co-expressed. After immunoprecipitation with SBP-antibodies, the samples were analyzed by SDS-PAGE and immunoblotting for FLAG and SBP. Blotting for tubulin served as a loading control.

**Figure S7.**
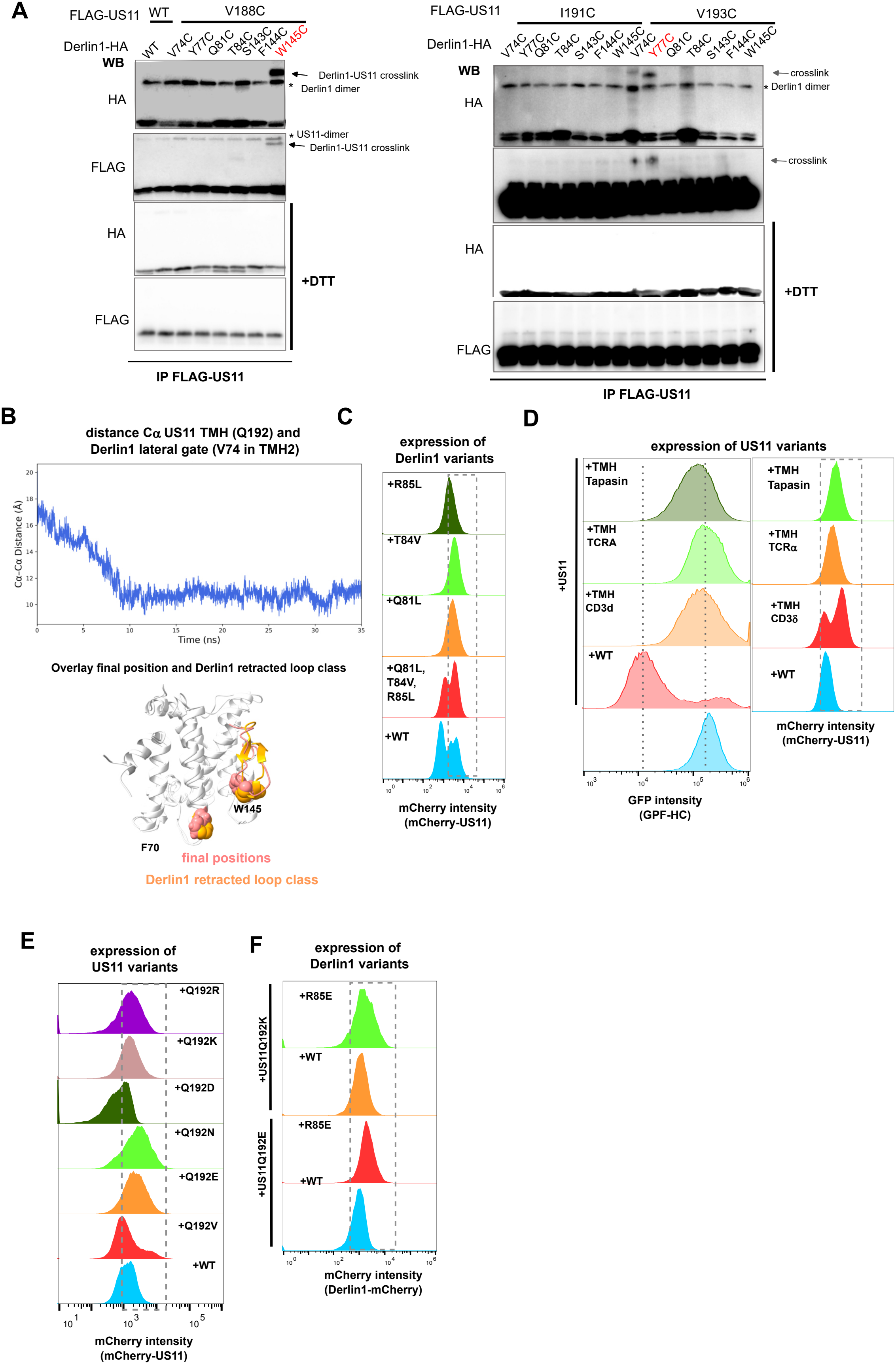
US11 binds to the lateral gate of Derlin1. (A) Disulfide crosslinking between Derlin1 and US11. Cysteines were introduced into TMH2 (residues V74, Y77, Q81, T84) or the gating loop (S143, F144, W145) of Derlin1-HA, as well as at three different positions of the TMH of FLAG-US11 (V188, I191, V193). Cells coexpressing these proteins were treated with the oxidant diamide. The samples were subjected to immunoprecipitation with FLAG antibodies and analyzed by non-reducing or reducing (+DTT) SDS-PAGE and immunoblotting for HA and FLAG. (B) Molecular dynamics simulation of the interaction of Derlin1 with the TMH of US11. The simulation was started with the loop in the gate-capping conformation. The upper panel shows the trajectory of the distance between residue Q192 in the TMH of US11 and I158 in TMH5 of the lateral gate of Derlin1. The lower panel shows the final conformation, in which the loop is in the retracted position and US11 located in the lateral gate (US11 is not shown). (C) Derlin1-mCherry expression levels in cells expressing the indicated Derlin1 mutants in TMH2 together with GFP-HC and US11. The cells were analyzed by flow cytometry. The GFP-HC levels are shown in Fig. 4D. The box highlights the gated mCherry-positive population that was used for GFP-HC level analysis. **(D)** Wild-type cells expressing GFP-HC were transfected with mCherry-tagged US11 variants in which the TMH was replaced by that of known ERAD substrates. The cells were analyzed by flow cytometry. GFP-HC levels are shown in the left panel and mCherry-US11 levels in the right panel. The box highlights the gated mCherry-positive population that was used for GFP-HC level analysis. (E) As in (C), but with wild-type cells expressing mCherry-tagged US11 with the indicated mutations in its TMH. mCherry-US11 expression levels are shown. GFP-HC levels are shown in Fig. 4E. (F) As in (C), but with expression of the indicated Derlin1 and US11 variants. GFP-HC levels are shown in Fig. 4F.

**Figure S8.**
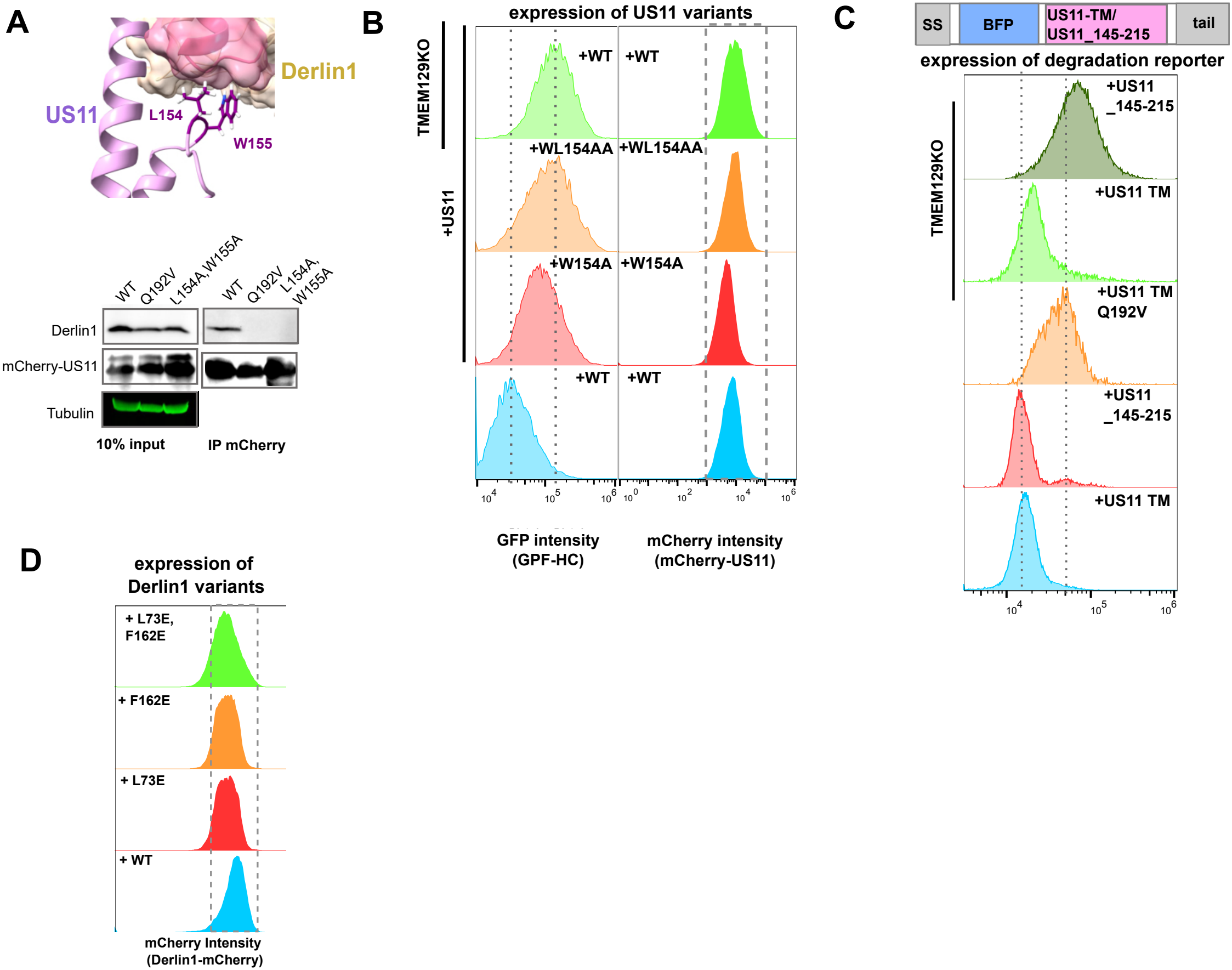
US11 binds to the lateral gate of Derlin1 via a luminal extension of its TMH. (A) A luminal segment next to the TMH of US11 contributes to the interaction with Derlin1. The cartoon shows the interacting residues and is based on the molecular dynamics simulation in (**Fig. S7B**). In the lower panel, wild-type cells were transfected with mCherry-US11 variants carrying mutations at the interface. The samples were subjected to immunoprecipitation with mCherry antibodies and analyzed by SDS-PAGE and immunoblotting with Derlin1 and mCherry antibodies. Blotting for tubulin served as a loading control. (B) Wild-type cells or TMEM129 knockout cells expressing GFP-HC were transfected with wild-type or mutant US11, as indicated. The mutations are at the luminal US11-Derlin1 interface. The cells were analyzed by flow-cytometry. (C) Constructs containing a signal sequence (ss), blue fluorescent protein (BFP), the TMH of US11 or the TMH plus luminal residues (residues 145 -204), and the cytosolic tail of HC containing lysine residues (see scheme) were expressed in wild-type or TMEM129 knockout cells. The cells were analyzed by flow-cytometry. (D) mCherry-Derlin1 with the indicated mutations in the Derlin1-Derlin1 interface was expressed together with GFP-HC and US11 in Derlin1 knockout cells. The cells were analyzed by flow-cytometry. Shown are the Derlin1-mCherry expression levels. GFP-HC levels are shown in Fig. 5D.

**Figure S9.**
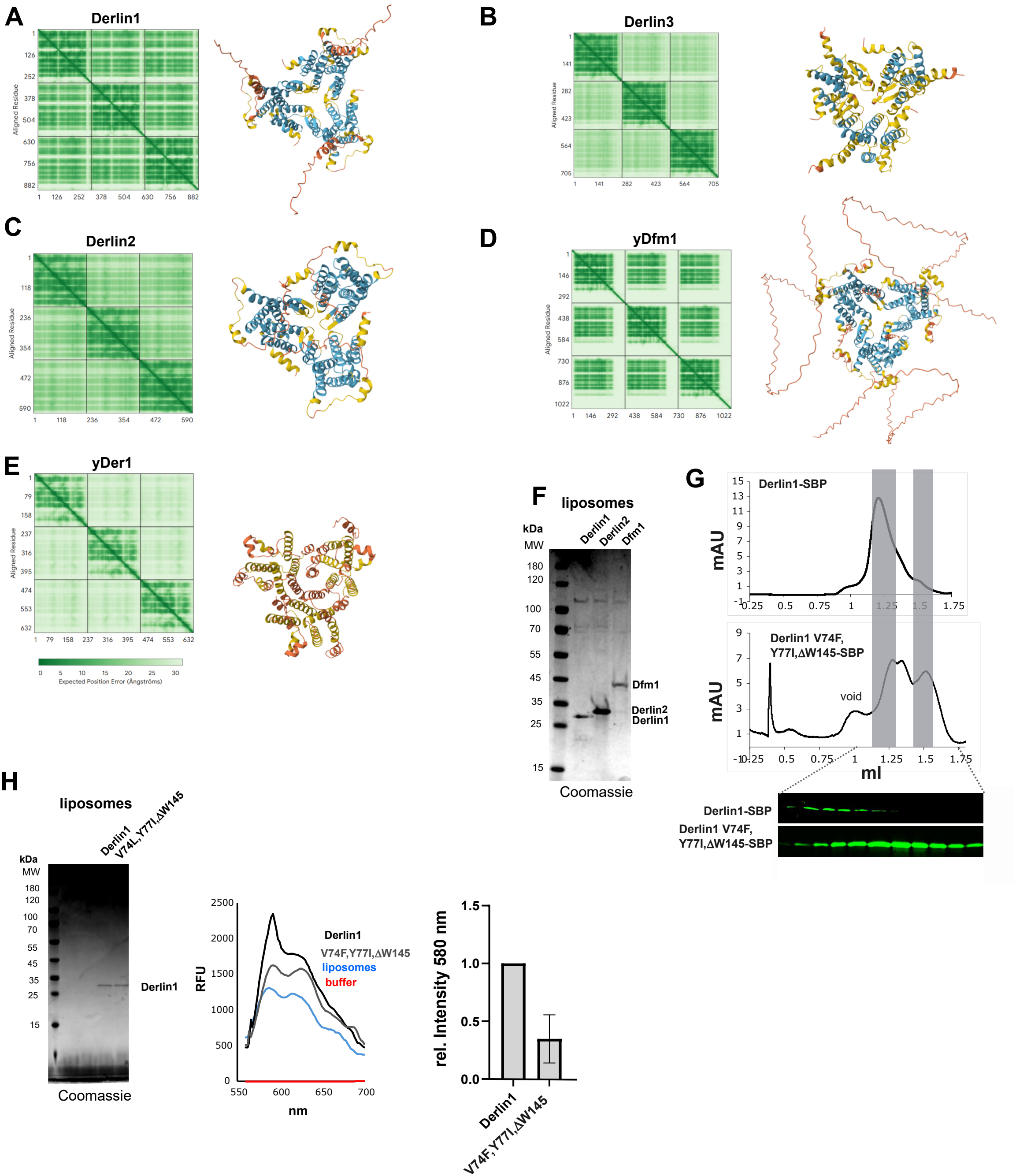
Derlin family members fall into two distinct classes. (A) AlphaFold3 was used to predict a trimer of human Derlin1. The left panel shows PAE plots and the right panel a cartoon model of the predicted trimer, colored according to the confidence of prediction (from blue to red). (B) As in (A), but for human Derlin3. (C) As in (A), but for human Derlin2. (D) As in (A), but for S. cerevisiae Dfm1 (yDfm1). (E) As in (A), but for S. cerevisiae Der1 (yDer1). (F) Liposomes containing Derlin1, Derlin2, or Dfm1 were analyzed by SDS-PAGE and Coomassie blue staining. (G) Derlin1-SBP or a Derlin1-SBP variant in which characteristic residues of Derlin1’s TMH2 and gating loop were replaced by those of Derlin2 were purified and subjected to SEC. Fractions were analyzed by SDS-PAGE and immunoblotting with SBP antibodies (lower panel). (H) In the left panel, liposomes containing either Derlin1-SBP or the mutant used in (G) were subjected to SDS-PAGE and Coomassie blue staining. In the middle panel, the liposomes were incubated with merocyanin540 and the fluorescent emission spectrum was recorded. In the right panel, the fluorescence at 580 nm is expressed relative to that of Derlin1.

**Figure S10.**
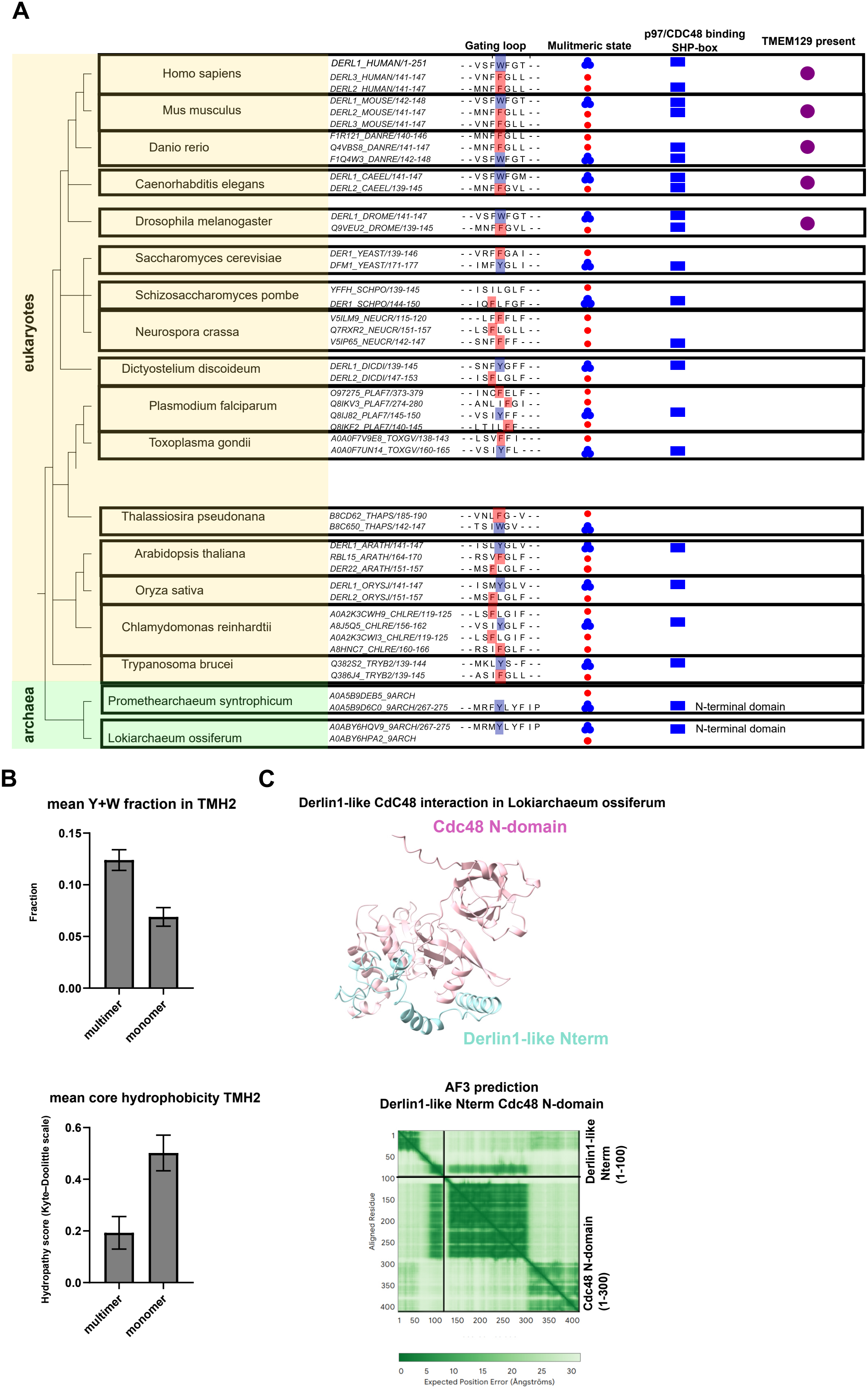
Two classes of Derlin family members in different organisms. (A) Derlin-related proteins in selected species from eukaryotes and Asgard archaea fall into two distinct classes. The evolutionary relationship of the selected species in shown on the left. The sequences of the gating loop are shown with the Trp (W), characteristic for the oligomerizing Derlin family members, in blue, and the Phe (F), characteristic for monomeric members, in red. All proteins were analyzed by Alphafold3 for their propensity to form trimers, using a cut-off of 0.56 for the ipTMscore (indicated by the symbols). The presence of a p97/Cdc48 ATPase-interacting SHP box is indicated. (B) The two Derlin classes differ in the fraction of Tyr plus Trp residues in TMH2 and in the hydrophobicity of TMH2. (C) A Derlin1-like protein of an archaeal species is predicted to from trimers (see panel (A)) and to interact through its N-terminal region with the N-terminus of a Cdc48-like ATPase. The upper panel shows the predicted structure

**Table S1.** Statistics for data collection and refinement.

| **Structure** |  |  |  |
|  | **TMEM129-Derlin1** | **Derlin1(focused) retracted loop** | **Derlin1(focused) capping loop** |
|---|---|---|---|
| **Data Accession** |  |  |  |
| PDB |  |  |  |
| EMDB |  |  |  |
| **Data collection** |  |  |  |
| Microscope | Titan Krios |  |  |
| Voltage (kV) | 300 |  |  |
| Detector | Gatan K3 |  |  |
| Energy filter | 10 eV |  |  |
| Magnification | 81 kX |  |  |
| Pixel size | 0.857 °A/px super resolution at 1/2 |  |  |
| Electron exposure (e<sup>-</sup>/A<sup>2</sup>) | 55 |  |  |
| Defocus range (μm) | -1.0- -2.5 |  |  |
| Micrographs collected | 4065 |  |  |
| **Reconstruction** |  |  |  |
| Software | CryoSparc v.4.7. |  |  |
| Particles extracted | 1,885,771 |  |  |
| Particles used in refinement | 81,332 | 40,557 | 41,138 |
| Symmetry | C3 | C1 | C1 |
| Overall resolution (°A) | 3.52 | 3.78 | 3.85 |
| Map sharpening B-factor (°A<sup>2</sup>) | 112.2 | 86.4 | 91.6 |
| Mask used for focus 3D classification |  | Derlin1 monomer | Derlin1 monomer |
| **Model building** |  |  |  |
| Non-hydrogen atoms | 11022 | 1783 | 1783 |
| Proteins residues | 1365 | 215 | 215 |
| B factors (°A) | 157.61 | 171.73 | 164.45 |
| R.M.S deviations |  |  |  |
| Bond length (°A) | 0.002 | 0.003 | 0.003 |
| Bond angle (°) | 0.545 | 0.726 | 0.721 |
| Ramachandran statistics (%) |  |  |  |
| Outliers | 0 % | 0% | 0% |
| Preferred | 97.49% | 96.24% | 98.12% |
| MolProbity score | 1.73 | 1.88 | 1.78 |
| C-beta deviations | NA | NA | NA |
| CaBALM outliers (%) | 0.82 | 1.37 | 1.9 |
| All-atoms clash score | 5.81 | 6.73 | 10.1 |
| Poor rotamers (%) | 2.58 | 2.16 | 2.16 |
| Model-map CC | 0.78 | 0.78 | 0.78 |

